# Capsid module exchange between deeply divergent dsRNA viruses revealed by structural modelling

**DOI:** 10.64898/2026.12.11.773263

**Authors:** Fauziah Mohd Jaafar, Edouard de Castro, David Moi, Gerardo Tauriello, Paul D Thomas, Jelle Matthijnssens, Houssam Attoui, Philippe Le Mercier

## Abstract

Capsid architecture is among the most conserved features of the virosphere, yet the proteins that build viral particles diverge so rapidly in sequence that many virion components remain unidentified. Here we resolve virion organizations across the double-stranded RNA virus orders *Reovirales* and *Ghabrivirales* by combining AlphaFold3 structure prediction with structural similarity searching. In *Reovirales*, the marine algal virus Micromonas pusilla reovirus (MpRV) outer capsid protein VP5 adopts the fold of birnavirus VP2 rather than that of any sedoreovirus capsid protein, despite no detectable sequence similarity. Electron microscopy of MpRV supports a three-layered particle of approximately 97 nm that sheds ring-shaped capsomers resembling those of birnaviruses to yield a 75 nm core and, on further treatment, a 45 nm subcore. Structure-based phylogenies place the MpRV polymerase and subcore within *Reovirales* while its outer capsid groups with birnaviruses, an incongruence consistent with ancient transfer of a capsid module between distant lineages. Applying the same approach across all recognized genera of both orders, we assign functions to 26 previously uncharacterized proteins, including a near-complete structural map of the human pathogen Colorado tick fever virus. Capsid modules may therefore have moved between deeply divergent viral lineages, producing mosaic virion architectures that sequence comparison cannot detect.

**Graphical abstract:** 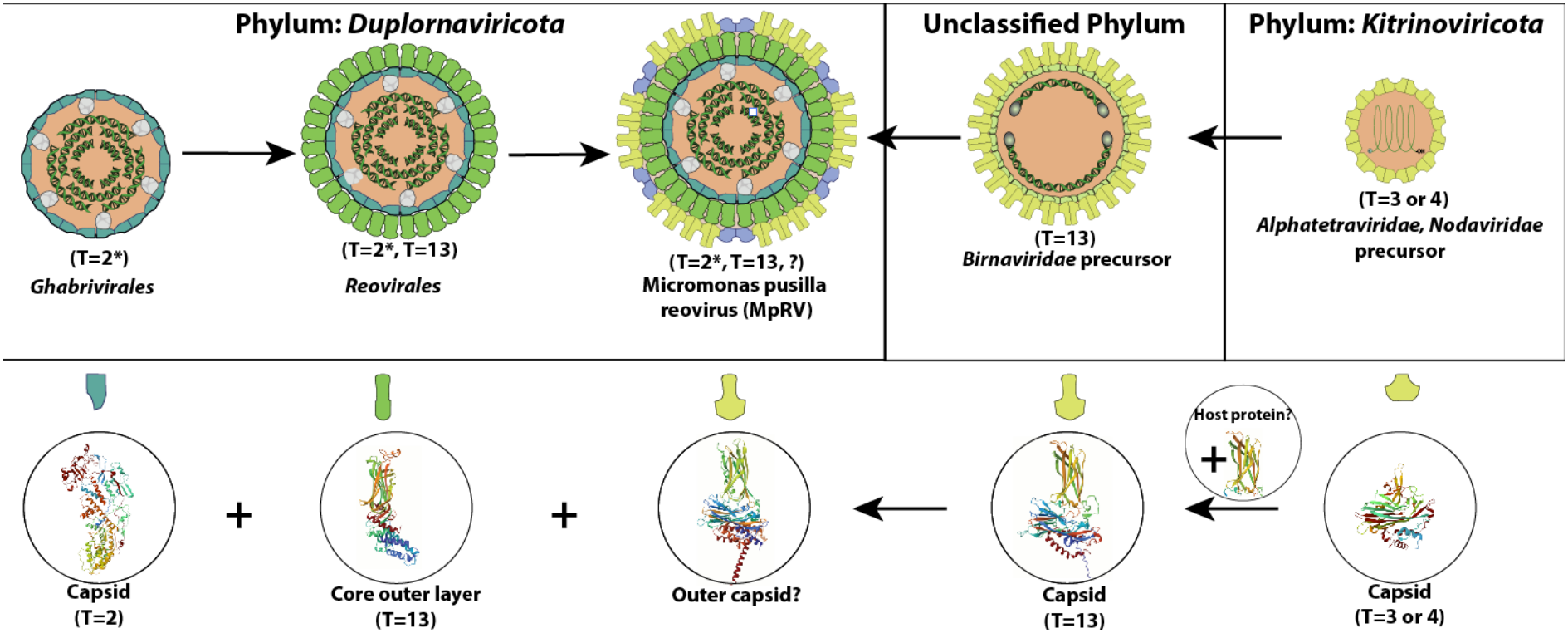

## Introduction

Double-stranded RNA (dsRNA) viruses represent a diverse and widespread group of viruses infecting organisms across all domains of life. Members of the orders *Reovirales* and *Ghabrivirales* comprise viruses infecting vertebrates, invertebrates, plants, fungi, and protists, and include important pathogens of medical, veterinary, and agricultural relevance.

Viral capsids are built from a small number of recurring protein folds, and these folds persist across evolutionary distances at which sequence similarity has long been erased (Abrescia et al., 2012; Cheng and Brooks, 2013). This conservation has made capsid architecture a primary source of evidence for deep viral relationships, which is how otherwise unrelated viruses come to be grouped into structural lineages (Woo et al., 2021). It also raises the question of whether capsid proteins are inherited strictly vertically within a lineage or can be acquired from elsewhere, and whether capsid structures are well placed to tell the two apart.

Such transfers are now well documented, though almost always with a DNA virus as the recipient. The single jelly-roll capsids of the *Cressdnaviricota* members appear to have been acquired from positive-sense ssRNA viruses on several independent occasions, from nodavirus-like donors in the bacilladnaviruses (Kazlauskas et al., 2017; Munke et al., 2022) and tombusvirus-like donors in the cruciviruses (de la Higuera et al., 2020; Roux et al., 2013), with the replication module supplied by a plasmid ancestor (Kazlauskas et al., 2019; Krupovic et al., 2009). The double jelly-roll module has spread comparably wide among dsDNA viruses of all three domains and their polinton-like relatives (Krupovic and Bamford, 2008; Krupovic and Koonin, 2015; Yutin et al., 2018), and the bidnaviruses combine capsid and replication genes drawn from four distinct sources (Krupovic and Koonin, 2014). Of note is the identification of a formidable evolutionary/structural relationship between the sigma-1 protein of orthoreoviruses (cell attachment protein) and the fiber protein of adenoviruses, despite the lack of sequence relatedness (Chappell et al., 2002). Whether gene transfer has happened between RNA viruses with unrelated replication modules is much less clear.

The double-stranded RNA viruses offer an unusually direct test of this idea. Members of the orders *Reovirales* and *Ghabrivirales* infect vertebrates, invertebrates, plants, fungi and protists, and their virions range from the single capsid shell of most *Ghabrivirales* to the three concentric layers of *Reovirales*, organized around a core that houses the transcriptional machinery (McClain et al., 2010; Procházková et al., 2021). Yet, for many genera it is not known which protein builds which layer. Sequence divergence within these orders is extreme, and virion components are routinely annotated only in the handful of species for which experimental structures exist (Matthijnssens et al., 2022b, 2022a). Comparative analysis of capsid architecture across the full diversity of these orders has therefore not been possible.

Protein structures are estimated to be conserved three- to tenfold more than amino acid sequences alone (Illergård et al., 2009), making structural information a powerful means of detecting homology among highly divergent proteins. Recent advances in protein structure prediction have greatly expanded the ability to infer protein function directly from sequence data (Mifsud et al., 2024). In particular, AlphaFold has achieved near-experimental accuracy in predicting protein structures (Jumper et al., 2021), enabling large-scale structural annotation of viral proteomes. More recently, AlphaFold3 (AF3) has extended these capabilities to macromolecular complexes and improved the modeling of proteins with limited sequence conservation (Abramson et al., 2024). When combined with fast structure comparison tools such as Foldseek (van Kempen et al., 2024) and emerging methods for multiple structural alignment (Gilchrist et al., 2026; Moi et al., 2025), these approaches open new opportunities to explore protein evolution and functional conservation beyond the limits of sequence-based analyses.

Recent large-scale efforts have applied structure prediction to viral proteomes using Alphafold2 (Mirdita et al., 2022): the Big Fantastic Virus Database (BFVD), which generated 351,242 predicted viral protein structures from UniRef30 clusters (Kim et al., 2025), and Viro3D, which produced structural models for more than 85,000 proteins from over 4,400 viruses using ICTV virus metadata (Litvin et al., 2025). Several of these datasets became available during the course of the present study and provided valuable reference resources for comparative analyses.

For dsRNA viruses, one structural observation has remained unresolved for two decades. The crystal structure of the birnavirus capsid revealed that its T=13 shell protein VP2 shares architectural features with the T=13 layer of sedoreoviruses, prompting the proposal that the reovirus intermediate capsid was acquired from a birnavirus-like ancestor (Coulibaly et al., 2005) Birnaviruses sit awkwardly in dsRNA virus taxonomy, remaining unassigned to a phylum within *Riboviria* in part because they encode a permuted polymerase (Pan et al., 2007). Birnaviruses and sedoreoviruses differ in their replication machinery, so shared capsid architecture is unlikely to reflect vertical inheritance from a common ancestor and instead points to horizontal transfer of a capsid gene. Whether any extant virus retains direct evidence of such an exchange, rather than the distant architectural echo seen in sedoreoviruses, has not been established.

However, a systematic structure-based annotation of capsid proteins across the full genetic diversity within the orders *Reovirales* and *Ghabrivirales* has not yet been undertaken. *Reovirales* virions can comprise up to three concentric capsid layers, and the nomenclature used to describe them varies across the literature. Here we adopt a terminology grounded in the biochemical stability and independent purifiability of each layer. We refer to the innermost T=2 layer as the *subcore*, the *core* as the structure formed by the two inner layers (elsewhere termed the inner and intermediate capsids), and the outermost layer as the *outer capsid*.

Here we show that Micromonas pusilla reovirus (MpRV) carries an outer capsid protein of birnavirus origin. Structural modelling of the MpRV proteome identifies VP5 as a close structural homologue of birnavirus VP2, a fold found nowhere else in *Reovirales*, while the MpRV polymerase and subcore remain unambiguously reovirid. Electron microscopy of purified virions resolves three concentric layers and ring-shaped capsomers consistent with the predicted VP5 fold, and hydrophobicity profiling identifies VP8 as the intervening T=13 shell. To establish that this architecture is genuinely exceptional rather than an artefact of divergent-protein modelling, we apply the same structure-guided annotation to reference members of every recognized genus in *Reovirales* and *Ghabrivirales*, assigning 26 previously uncharacterized virion proteins and completing the structural map of Colorado tick fever virus. Together these results indicate that capsid modules can be exchanged between dsRNA virus lineages separated by the whole span of their evolutionary history.

## Results

To establish a systematic framework for structure-based annotation of capsid proteins in eukaryotic dsRNA viruses, we first assessed the feasibility and performance of current protein structure prediction approaches. As a proof of concept, we analyzed the proteome of Colorado tick fever virus (CTFV), a tick-borne human arbovirus, for which only one of the twelve genome segments had been functionally characterized. This initial analysis enabled optimization of a structure-guided annotation workflow, which was subsequently applied to the systematic identification of uncharacterized proteins across viruses of the orders *Reovirales* and *Ghabrivirales*. We therefore first sought to determine whether structure-based modeling could resolve the functional organization of the CTFV proteome.

### AI-based structural modeling assigns functions across the CTFV proteome

The genome of CTFV comprises 12 dsRNA segments encoding 12 viral proteins (Attoui et al., 2005). Apart from the RNA-dependent RNA polymerase (RdRp), previously identified by sequence similarity, the functions of the remaining proteins have remained unresolved, though some predictions were initially made based on sequence comparisons. To characterize the CTFV proteome, we systematically predicted the structures of all CTFV proteins and inferred function based on three-dimensional fold similarity.

Structural models were generated using AF3 and compared with predictions from AF2 available models from the BFVD and Viro3D databases. AF3 consistently produced higher-confidence structures for these highly divergent viral proteins (supplementary figure S1). Eight proteins yielded robust models with pTM scores above 0.5 (VP1, VP2, VP3, VP4, VP5, VP9, VP10, and VP11), enabling structure-based functional analysis (Figure 1). Structural similarity searches against experimentally determined structures in the Protein Data Bank using Foldseek enabled the functional assignment of four previously uncharacterized proteins. VP2 adopts the canonical fold of Bombyx mori cypovirus 1 (BmCPV-1) subcore protein (PDB:3JB1). The structure is conserved but the sequence presents no similarity to BmCPV-1 capsid protein (Figure 2). VP3 is similar to the capping turret architecture displaying the three enzymatic domains of BmCPV-1 (PDB:3JB1), VP4 matches the Grass carp reovirus (GCRV) outer capsid protein (PDB:3IYL) confirming previously identified evolutionary links between coltiviruses and aquareoviruses (Mohd Jaafar et al., 2008), and VP10 displays structural features similar to BmCPV-1 NTPase (PDB:6TZ2). Together, these assignments establish the core architectural framework of the CTFV virion directly from predicted structures.

**Figure 1.**
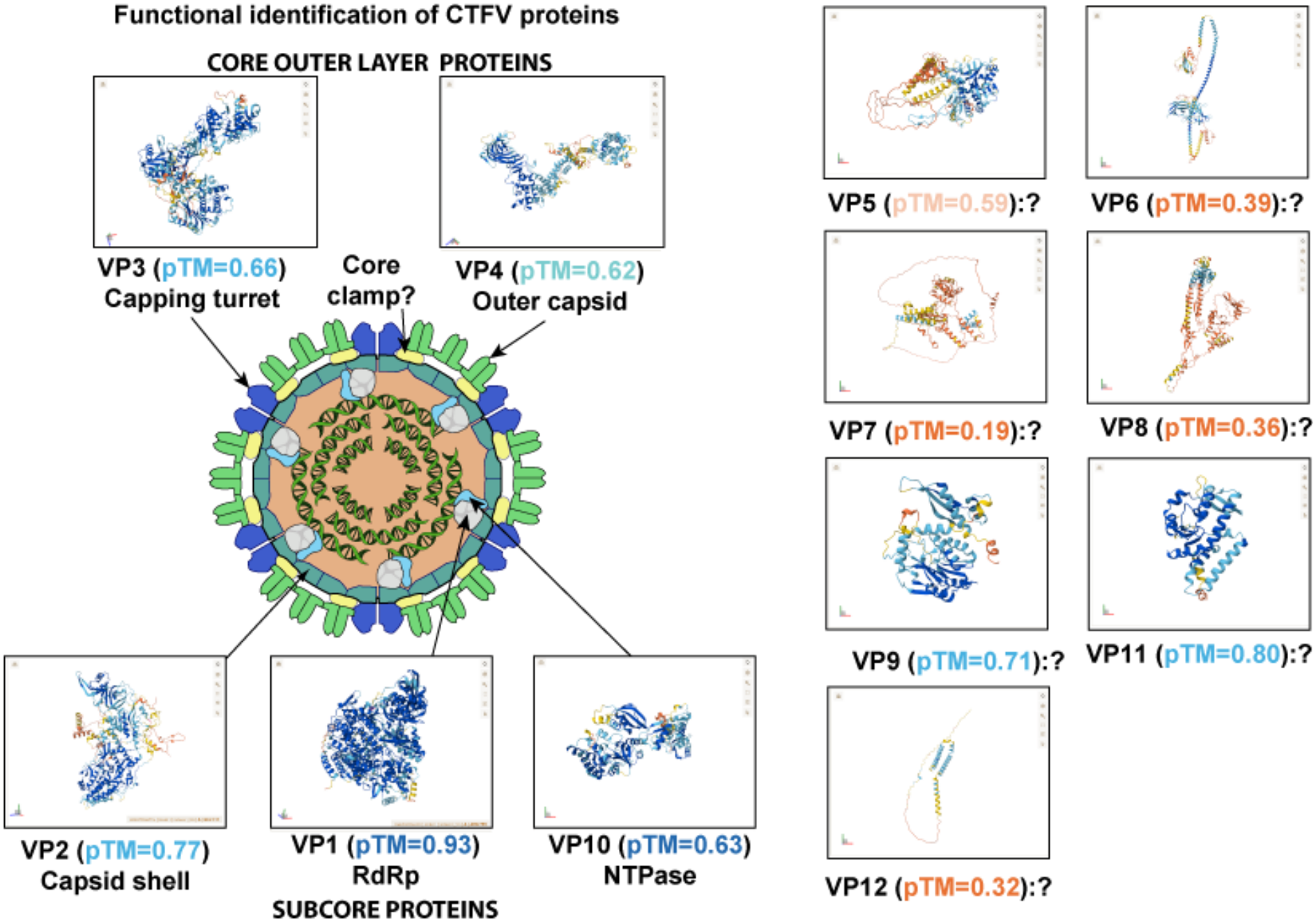
Structural modeling and functional annotation of the 12 Colorado tick fever virus (CTFV) proteins. Predicted Template Modeling scores (pTM) and functions inferred from Foldseek structural similarity searches are shown for each protein. The virion schematic highlights the five structural proteins identified through structure-based analysis: capsid shell, RdRp, NTPase, Capping turret and Outer capsid. Protein models are colored according to their predicted Local Distance Difference Test (pLDDT) confidence scores: dark blue, very high confidence (pLDDT > 90); light blue, confident (70– 90); yellow, low confidence (50–70); orange, very low confidence (< 50).

**Figure 2:**
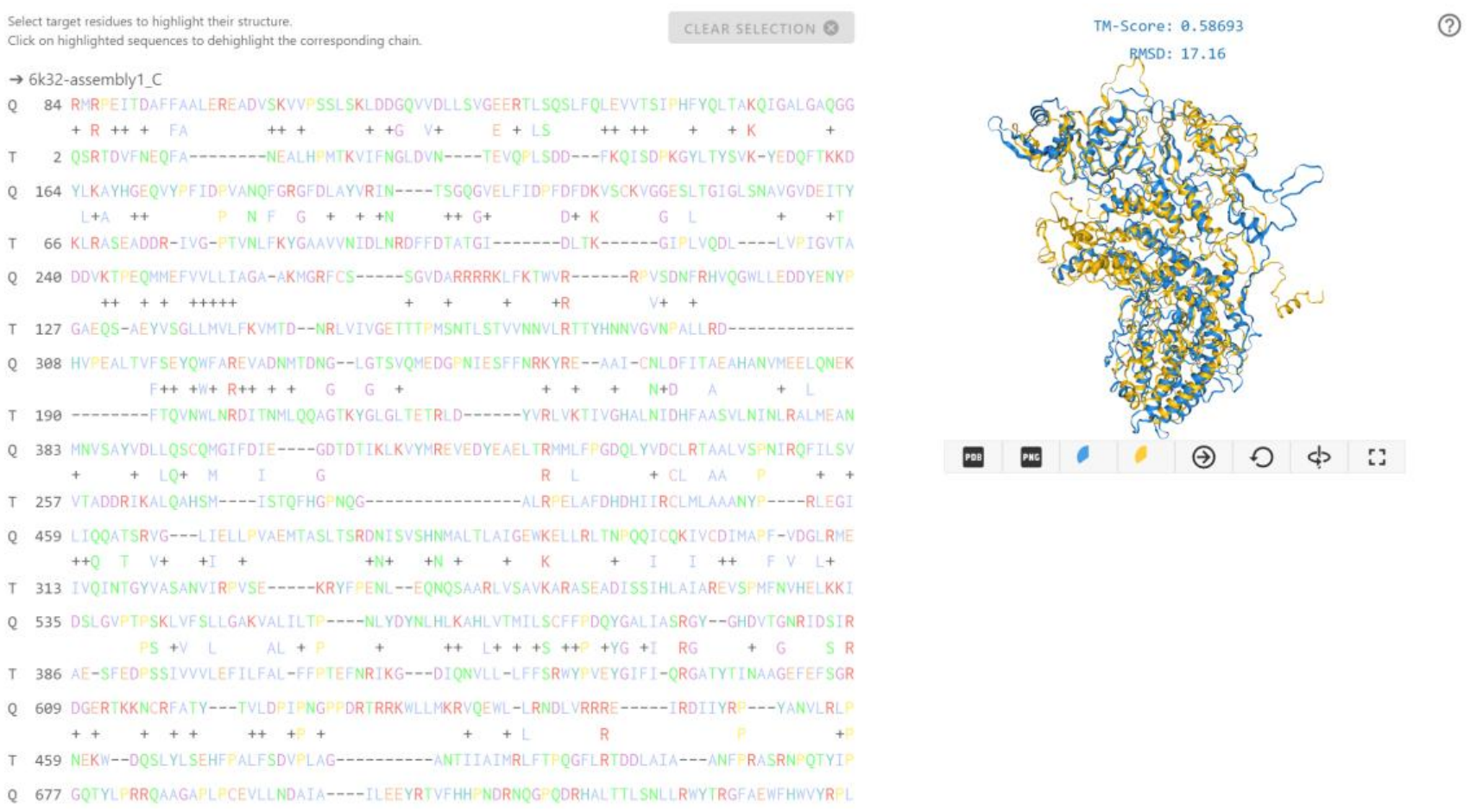
Comparison of the modelled CTFV VP2 protein with the closest Foldseek hit, the cypovirus capsid (PDB: 6K32). The folds are similar, as indicated by a TM-score of 0.58 (values above 0.5 indicate a shared fold), whereas sequence alignment reveals no detectable similarity. The root mean square deviation (RMSD), the average distance between corresponding atoms after superposition (Kufareva and Abagyan, 2012), is 17.16 Å.

Beyond capsid components, structural modeling provided additional functional insights. VP9 lacks global similarity to known viral proteins; however, its C-terminal domain displays a conserved dsRNA-binding fold, suggesting a role in viral RNA recognition or regulation. In contrast, VP11 shows no detectable structural homology to known proteins despite a moderate pTM score, indicating that it may represent a previously undescribed viral fold or perform a lineage-specific function (Figure 1).

Collectively, these analyses define the structural organization of the CTFV proteome and reveal both conserved and virus-specific components that were not detectable through sequence-based analyses alone.

### CTFV protein folding comparison between AlphaFold2 and AlphaFold3

AF3 was developed to model macromolecular complexes and is less dependent on multiple sequence alignments (MSAs), potentially offering advantages for viral protein structure prediction. To benchmark its performance relative to AF2, we compared AF3-derived structures of CTFV proteins with AF2 models available in the Viro3D database (12 proteins) and the BFVD resource (one full-length model and eight fragments).

Across the 12 proteins analyzed, AF3 produced eight models with pTM scores above 0.5, compared with four for AF2, and exhibited a mean pTM increase of approximately 0.1 relative to AF2. AF3 outperformed AF2 for all proteins except VP9, for which the AF2 model displayed higher confidence (AF2 pTM = 0.80; AF3 pTM = 0.71).

Proteins modeled with higher confidence by AF3 also yielded stronger structure-based functional assignments (Figure 3). AF3 models generated more significant Foldseek matches, reflected in improved E-values compared with corresponding AF2 structures. This indicates that the gain in structural confidence primarily enhanced the sensitivity and robustness of downstream functional annotation, rather than introducing qualitatively new detectable matches. Nevertheless, for many proteins, analysis of clustered models in Viro3D and BFVD suggested similar functional assignments, consistent with the Foldseek results.

**Figure 3:**
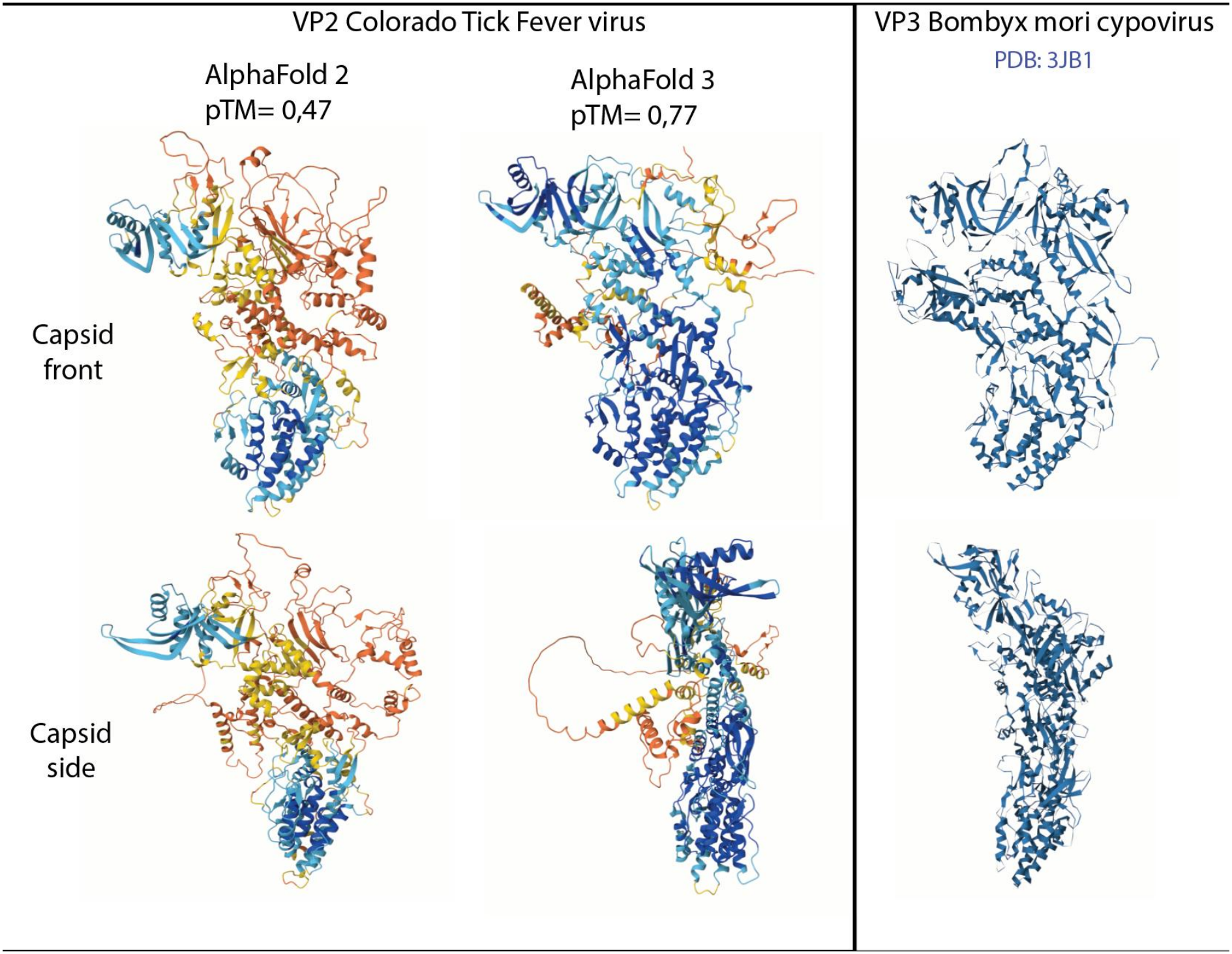
Example of modelling made by AlphaFold2 (Viro3D) or AF3 for CTFV VP2, the subcore T=2 protein. The experimental structure of Bombyx mori cypovirus VP3 is the closest similar structure and is there for reference. Models are colored by pLDDT: dark blue, very high confidence (>90); light blue, confident (70–90); yellow, low confidence (50–70); and orange, very low confidence (<50).

Overall, these findings indicate a modest but functionally meaningful improvement of AF3 over AF2 for viral protein modeling. Based on this performance, AF3 was selected for all subsequent structural modeling and functional inference of viral proteins.

### Structural modeling across *Reovirales*

Structural modeling was applied to investigate protein function across the order *Reovirales*. For each of the 16 recognized genera, one reference genome was selected, along with the unclassified *Idnoreovirus*, Operophtera brumata reovirus (ObRV), prioritizing sequences from RefSeq and ICTV. The selected genomes encode for at least 183 proteins, of which 37 have experimentally determined structures. All proteins were modeled using AF3.

Structure-based comparison with Foldseek identified similarities that enabled functional assignment for 48 proteins (indicated by green or orange background in table 1 and 2). Among these, 22 had functions previously inferred from sequence similarity (green background), while 26 were previously uncharacterized (orange background). Notably, this analysis provided the first structural identification of core virion proteins for CTFV (*Coltivirus*), Fiji disease virus (*Fijivirus*), Chryphonectria parasitica mycoreovirus 1 (*Mycoreovirus*), Aedes pseudoscutellaris reovirus (*Dinovernavirus*), and Eriocheir sinensis reovirus 1 (*Cardoreovirus*). In addition, the structural annotation of Rice ragged stunt virus (*Oryzavirus*) and Mud crab reovirus (*Crabreovirus*) was completed.

**Table 1.** Structural coverage of Spinareoviridae core and capsid proteins. Each cell lists the protein assigned to a structural module and its supporting evidence — an experimentally determined structure (PDB accession, in bold) or an AlphaFold model with its pTM confidence score. Cell colour encodes the annotation status (see legend); amber marks functions newly identified through structural modelling in this study. Question marks denote uncertain assignments; “no” indicates the module is absent in that virus.

| **Genus** | **Virus (abbrev.)** | **Subcore**<br>*T=2* | **Capping turret** | **RdRp** | **NTPase** | **Core outer layer** | **Outer capsid 1** | **Outer capsid 2** | **Seg.** | **Assembly** |
|---|---|---|---|---|---|---|---|---|---|---|
| ***Orthoreovirus*** | Mammalian orthoreovirus 3 (MRV3) | **Lambda3**<br>**6XF7** | **Lambda2**<br>**7ELL** | **Lambda1**<br>**2CSE** | **Mu2**<br>**7ELH** | **Sigma2**<br>**2CSE** | **Mu1**<br>**2CSE** | **Sigma1,Sigma3**<br>**2CSE** | 10 | GCF_006298385 |
| ***Aquareovirus*** | Grass Carp reovirus (GCRV) | **VP3**<br>**3IYL** | **VP1**<br>**3IYL** | **VP2**<br>**3IYL** | **VP4**<br>**3IYL** | **VP6**<br>**3IYL** | **VP5**<br>**3IYL** | **VP7**<br>pTM = 0.4<br>*swiss-model 0.70* | 11 | GCA_023159265 |
| ***Coltivirus*** | Colorado Tick Fever virus (CTFV) | **VP2**<br>pTM = 0.96 | **VP3**<br>pTM = 0.80 | **VP1**<br>pTM = 0.92 | **VP10**<br>pTM = 0.63 | **?**<br>— | **VP4**<br>pTM = 0.62 | **?**<br>— | 12 | GCF_000853265 |
| ***Cypovirus*** | Bombyx mori cypovirus1 (BmCPV-1) | **VP1(s1)**<br>**3JB1** | **VP3(s4)**<br>**3JB1** | **VP2(s2)**<br>**6TZ2** | **VP4(s6)**<br>**6TZ2** | **VP5 (s8)**<br>**3IZX** | **no**<br>— | **no**<br>— | 10 | GCA_023157015 |
| ***Fijivirus*** | Fiji disease virus (FDV) | **VP2**<br>pTM = 0.66<br>*BFVD 79* | **VP3**<br>pTM = 0.42<br>*BFVD 79* | **VP1**<br>pTM = 0.91 | **VP8**<br>pTM = 0.64 | **VP7.1**<br>pTM = 0.79 | **?**<br>— | **?**<br>— | 10 | GCF_000863765 |
| ***Mycoreovirus*** | Cryphonectria parasitica mycoreovirus-1 (CpMYRV1) | **VP2**<br>pTM = 0.82 | **VP3**<br>pTM = 0.37 | **VP1**<br>pTM = 0.93 | **VP6**<br>pTM = 0.53 | **?**<br>— | **?**<br>— | **?**<br>— | 11 | GCF_000879395 |
| ***Dinovernavirus*** | Aedes pseudoscutellaris reovirus (APRV) | **VP3**<br>pTM = 0.83 | **VP5**<br>pTM = 0.85 | **VP2**<br>pTM = 0.93 | **VP6**<br>pTM = 0.71 | **VP7**<br>pTM = 0.77 | **no**<br>— | **no**<br>— | 9 | GCF_000866085 |
| ***Oryzavirus*** | Rice ragged stunt virus (RRSV) | **P3**<br>pTM = 0.83 | **P2**<br>pTM = 0.70 | **P4A**<br>pTM = 0.94 | **P7**<br>pTM = 0.73 | **P8B?**<br>pTM = 0.43 | **P9?**<br>pTM = 0.62 | **no**<br>— | 10 | GCF_000852965 |
| ***Idnoreovirus*** | Diadromus pulchellus idnoreovirus1 (DpIRV1) | **VP2?**<br>pTM = 0.34<br>*BFVD 67* | **?**<br>— | **?**<br>— | **?**<br>— | **?**<br>— | **?**<br>— | **?**<br>— | 10 | GCF_002834005 |
| ***Idnoreovirus*** | Operophtera brumata reovirus 1 (ObRV) | **VP2**<br>pTM = 0.77 | **VP3**<br>pTM = 0.43<br>*BFVD 83* | **VP1**<br>pTM = 0.92 | **?**<br>— | **?**<br>— | **?**<br>— | **?**<br>— | 10 | GCF_000865965 |

**Legend**
Experimental structure (PDB)
Confirmed by structural modelling
Newly identified by structural modelling
Not applicable / absent
Seg. = number of genomic segments. Assembly = NCBI RefSeq/GenBank assembly accession. PDB codes are shown in bold monospace; pTM = predicted TM-score from AlphaFold modelling; BFVD = Big Fantastic Virus Database model.

Overall, structure-guided modeling enabled the identification of most structural virion proteins across reference *Reovirales* members, with AF3 providing reliable models for most proteins analyzed.

For Diadromus pulchellus idnoreovirus (DpIRV), AF3 modeling did not yield reliable structural proteins. Integration of available models from Viro3D and BFVD identified VP2 as the subcore T=2 protein, with pLDDT scores of 48.6 and 67.9, respectively. Other structural proteins could not be resolved, consistent with the incomplete genome of DpRV, for which only seven of the expected 10– 11 segments have been sequenced (Bigot et al., 1995). In contrast, the related ObRV genome produced better structural models, identifying capsid and capping turret proteins, and having RdRp already identified. Close similarity between DpRV and ObRV capsids indicates that the latter belongs to genus *Idnoreovirus* as previously suggested (Graham et al., 2008) and serves as a more complete reference than DpRV.

Similarly, AF3 modeling of Micromonas pusilla reovirus (MpRV; *Mimoreovirus*) failed to identify the subcore T=2 protein and capping enzyme. BFVD data assigned VP3 as the subcore T=2 protein with a pLDDT score of 79.7, whereas the corresponding AF3 model had a pTM score of 0.2. The capping enzyme could not be reliably predicted.

### Birnavirus-like capsid architecture in Micromonas pusilla reovirus

Structural modeling of the MpRV proteome did not identify a canonical reovirus capsid protein forming the T=13 outer shell typical of sedoreoviruses. Instead, modeling of VP5 revealed a strong structural similarity to VP2, the capsid protein of Infectious bursal disease virus (IBDV; *Birnavirus*), with high confidence (Foldseek E-value = 3.45 × 10⁻¹⁸). IBDV VP2 forms the T=13 icosahedral capsid of birnaviruses but exhibits a distinctive topology compared with the core outer layer T=13 capsid proteins of sedoreoviruses.

Members of the family *Birnaviridae* possess double-stranded RNA genomes but are currently not assigned to a phylum within the *Riboviria*. Unlike members of the order *Reovirales*, birnaviruses lack a subcore T=2 capsid, and their T=13 capsid protein is produced from a polyprotein precursor (Duncan et al., 1987). The strong structural similarity between MpRV VP5 and IBDV VP2 therefore suggests that the T=13 shell of MpRV is evolutionarily closer to that of birnaviruses than to those of other sedoreoviruses, consistent with an ancient horizontal gene transfer event between distantly related dsRNA viruses.

The MpRV VP5 model comprises two perpendicular jelly-roll domains closely resembling those of IBDV VP2 (Figure 4), with extended N- and C-terminal regions forming α-helices oriented toward the interior of the T=13 icosahedral capsid. In contrast, comparison with the core outer layer of Rotavirus A (*Rotavirus alphagastroenteritidis*) shows that, although both proteins share a vertically oriented jelly-roll topology, their core architectures are markedly different, indicating that they are unlikely to share a close evolutionary origin. When the predicted MpRV VP5 structure was fitted onto th IBDV VP2 subcore capsid model, both layers displayed essentially identical diameters. This observation argues against VP5 forming a canonical birnavirus-like T=13 capsid surrounding the VP3 T=2 subcore and suggests that its organization within the MpRV particle differs from that observed in birnaviruses.

**Figure 4.**
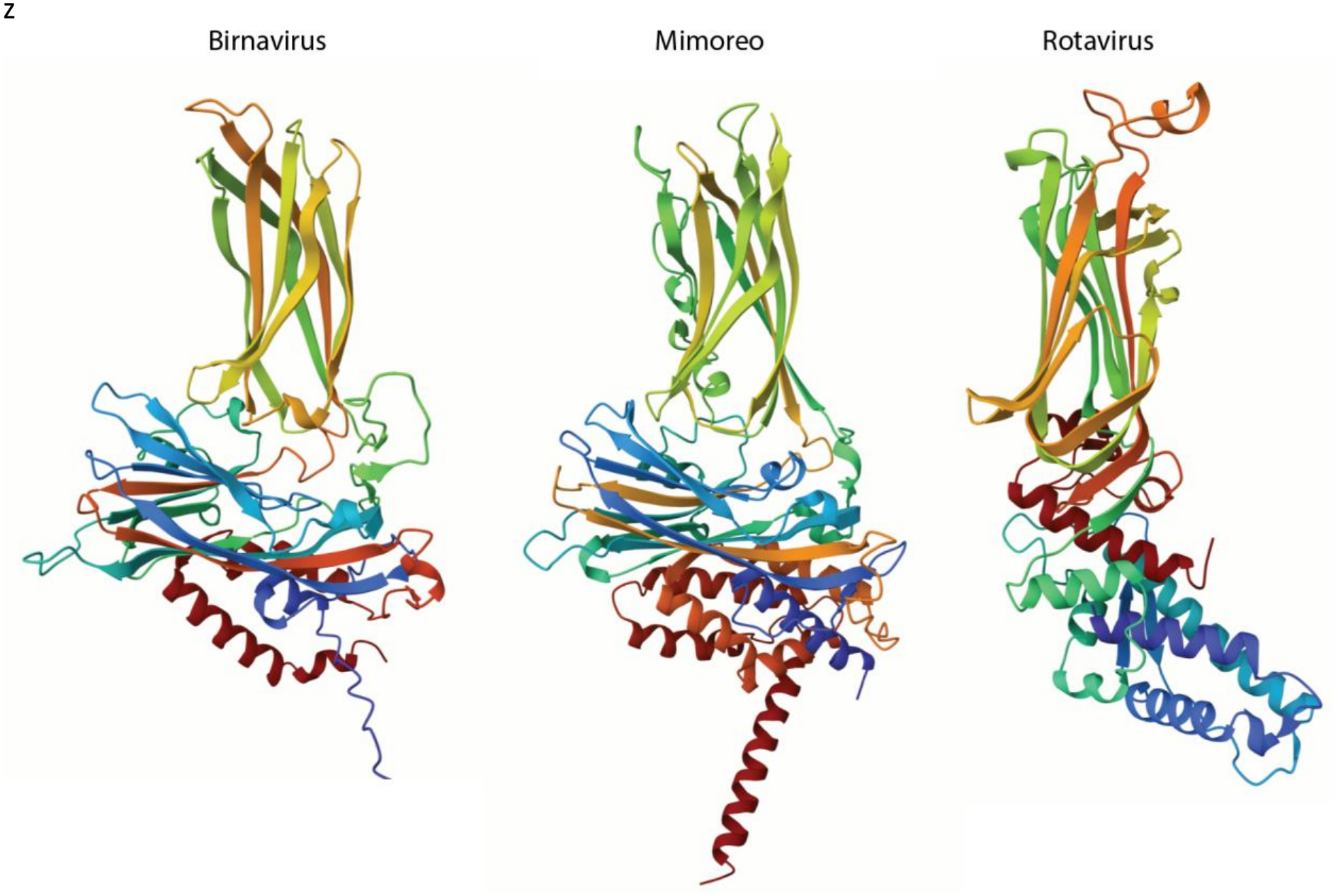
Comparison of T=13 capsid shell proteins from IBDV (*Avibirnavirus*) VP2 (PDB: 1WCE), Micromonas pusilla reovirus (*Mimoreovirus*) VP5 structural model, and Rotavirus A (*Rotavirus*) VP6 (PDB: 4V7Q, chain C). Structures are colored according to amino acid position, from blue at the N-terminus to red at the C-terminus.

### Identification of the MpRV T=13 core shell protein

Structural modeling did not identify a sedoreovirus-like T=13 core shell protein in the MpRV proteome. A similar limitation was observed for wound tumour virus (WTV), for which AF3 failed to recover structural similarity between the experimentally characterized phytoreovirus P8 protein (Zheng et al., 2000) and its homolog from rice dwarf virus (RDV, PDB accession number: pdb_00001uf2) (data not shown).

Hydrophobicity profiles are solid indicators for related/homologous proteins (Attoui et al., 2002a, 2002b; Mohd Jaafar et al., 2014, 2008). To identify the protein forming the T=13 outer layer of the MpRV core, we compared hydrophobicity profiles of experimentally characterized T=13 proteins from representative sedoreoviruses, including Bluetongue virus VP7, Rotavirus A VP6, and phytoreovirus P8 proteins. These proteins displayed highly similar hydrophobicity profiles despite limited sequence conservation. Among the candidate MpRV proteins, VP8 exhibited the closest profile to these conserved T=13 proteins, whereas VP7 and VP9 did not (Figure 5). These results suggest that VP8 most likely forms the T=13 shell surrounding the subcore of MpRV.

**Figure 5:**
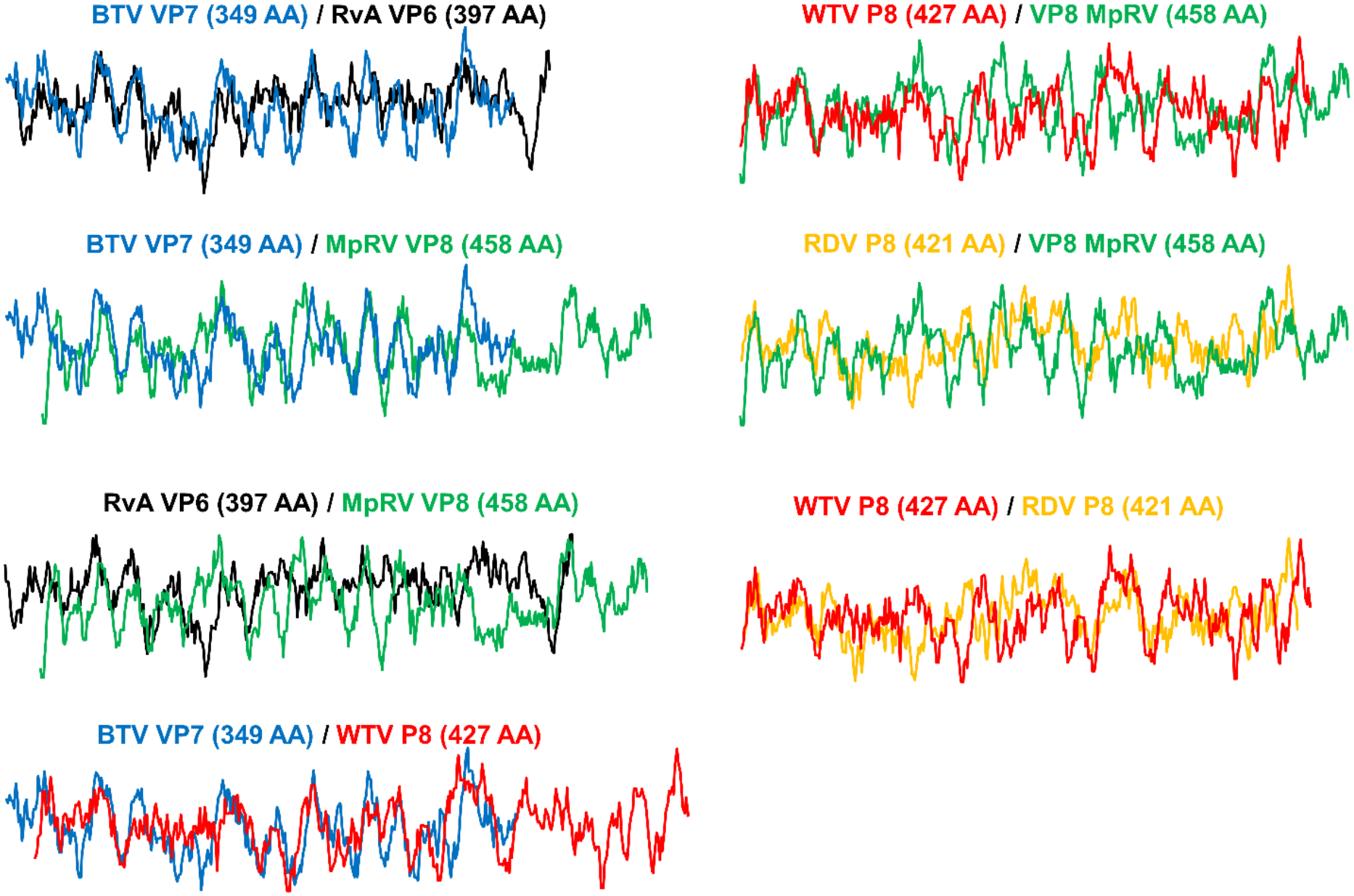
comparison of hydrophobicity profiles of various known T=13 proteins of viruses belonging to family *Sedoreoviridae*. These include BTV VP7, RVA VP6, RDV and WTV P8. Note the close resemblance between hydrophobicity profiles of BTV VP7 and RVA VP6 or of BTV VP7 and the WTV P8.

### Electron microscopy supports a three-layered MpRV capsid architecture

Electron microscopy of Percoll-purified MpRV particles revealed virions with a mean diameter of approximately 97 nm and a fuzzy external surface (Figure 6A). In the same preparations, detached ring-shaped capsomers were frequently observed on the grid surface. These structures closely resemble the ring-shaped capsomers formed by the birnavirus VP2 protein and are consistent with the predicted structure of MpRV VP5, suggesting that VP5 constitutes an outer capsid layer that can be released during purification.

**Figure 6:**
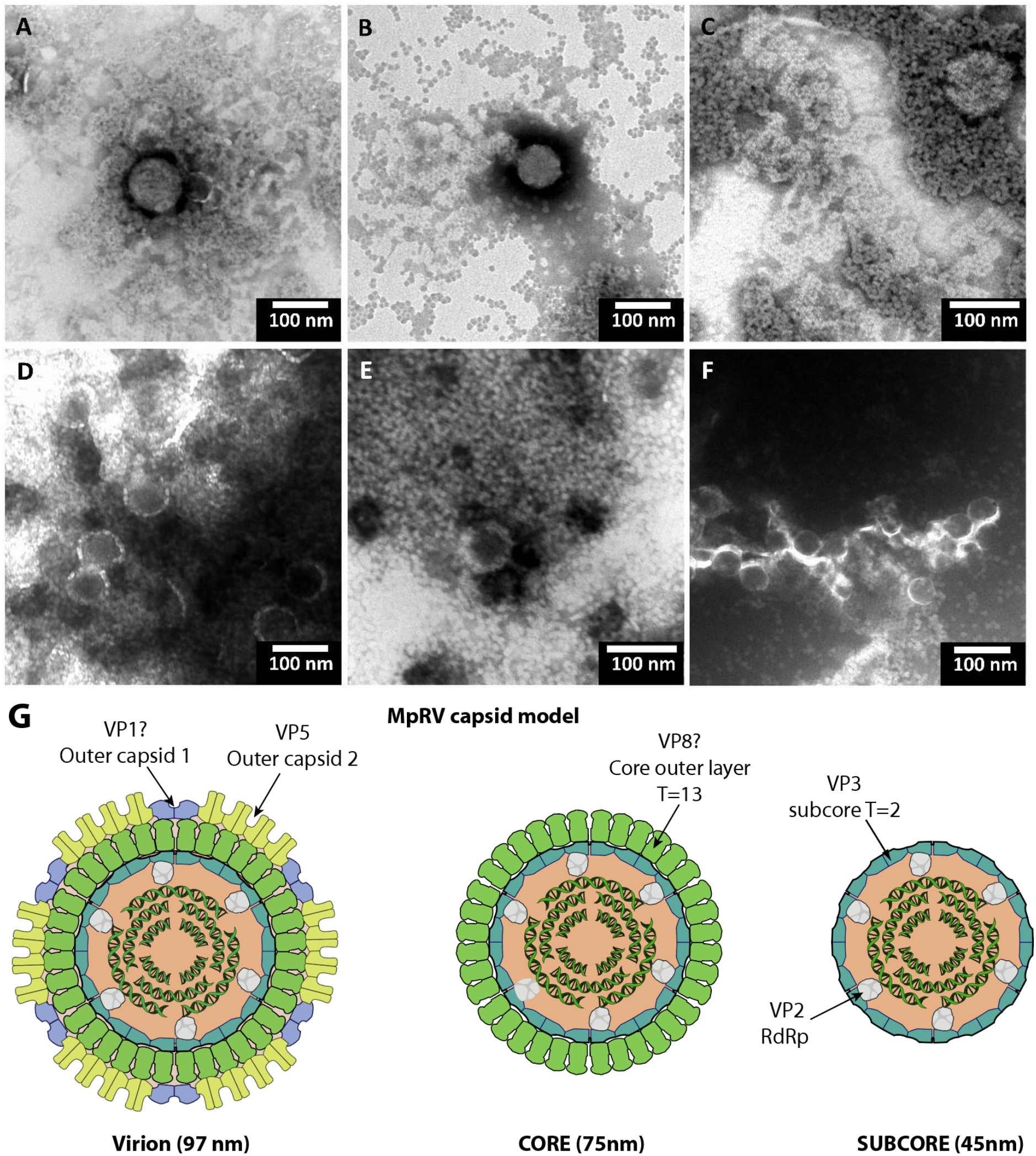
Electron micrographs of purified MpRV particles with various treatments. Grids were stained with potassium phosphotungstate. (**A):** Whole MpRV particles purified on Percoll gradient. The mean diameter of these particles is ∼97nm. (**B, C)**: Whole MpRV particles purified on Percoll gradient followed by further purification on a discontinuous caesium chloride gradient. The mean diameter of these particles is ∼75nm. Note the layer of the ring-shaped capsomers visible in the micrographs. (**D, E)**: Whole MpRV particles purified on Percoll gradient followed by a short treatment (3min) treatment with CaCl2 1.5M. The mean diameter of the particles is ∼75nm. (**F):** Whole MpRV particles purified on Percoll gradient followed by a treatment with CaCl2 1.5M for 30min at 37°C. The mean diameter of these particles is ∼45nm. **(G)** MpRV structural models: the complete viral particle (∼97 nm, as in A), the core (∼75 nm, as in B–E), and the subcore (∼45 nm, as in F).

Following CsCl treatment, particle diameter decreased to approximately 75 nm (Figure 6B-C), comparable to the cores of other sedoreoviruses. Similar particles were observed after short exposure to 1.5 M CaCl₂ (Figure 6D-E), indicating loss of the external VP5 layer.

Prolonged CaCl₂ treatment generated smaller particles of approximately 45 nm diameter with smooth surfaces (Figure 6F). These particles are reminiscent of reovirus subcores and likely correspond to the innermost subcore. Together, these observations support a three-layered MpRV architecture composed of a T=2 subcore, an intermediate T=13 shell likely formed by VP8, and an external VP5 capsid layer (Figure 6G).

### Identification of capsid proteins in the order *Ghabrivirales*

We next applied the same structure-based annotation approach to viruses of the order *Ghabrivirales*. These viruses typically form a single T=2* capsid and lack classical capping enzymes; consequently, for many species, the capsid protein was the only virion component requiring identification. Proteins from 22 reference viruses, were analyzed.

Four viruses encode their structural proteins as a polyprotein. For these viruses, the full-length polyprotein was modeled using AF3, and individual protein domains were subsequently identified using Foldseek. The capsid protein was then modeled separately.

AF3 successfully identified 5 previously uncharacterized capsid proteins from viruses belonging to the suborders *Alpha*- and *Gammatotivirineae* (Table 3) but failed to do so for 5 out of 7 representative viruses of the *Betatotivirienae*. Searches of Viro3D and BFVD for the latter group revealed a capsid structure only for Pythium polare RNA virus 1 (*Ootivirus*).

### Structure-based phylogenetic of *Reovirales* subcore T=2 proteins

Phylogenetic analyses are traditionally based on multiple sequence alignments (MSA). Multiple structure alignment (MSTA) extends this approach to proteins that share structural similarity despite lacking detectable sequence conservation. Several studies have demonstrated the complementarity of structure-based alignments to sequence-based phylogenies (Litvin et al., 2025; Mifsud et al., 2024; Simmonds et al., 2025).

The capsid proteins identified in this work for *Reovirales* members share a conserved structural topology (Figure 7A) despite the absence of significant sequence conservation. The resulting structural models therefore enable, for the first time, a structure-based phylogenetic analysis of these capsid proteins. We applied FoldMason (Gilchrist et al., 2026), a progressive MSTA method that combines the pairwise structural aligners Foldseek and TM-align to generate multiple structural alignments.

**Figure 7.**
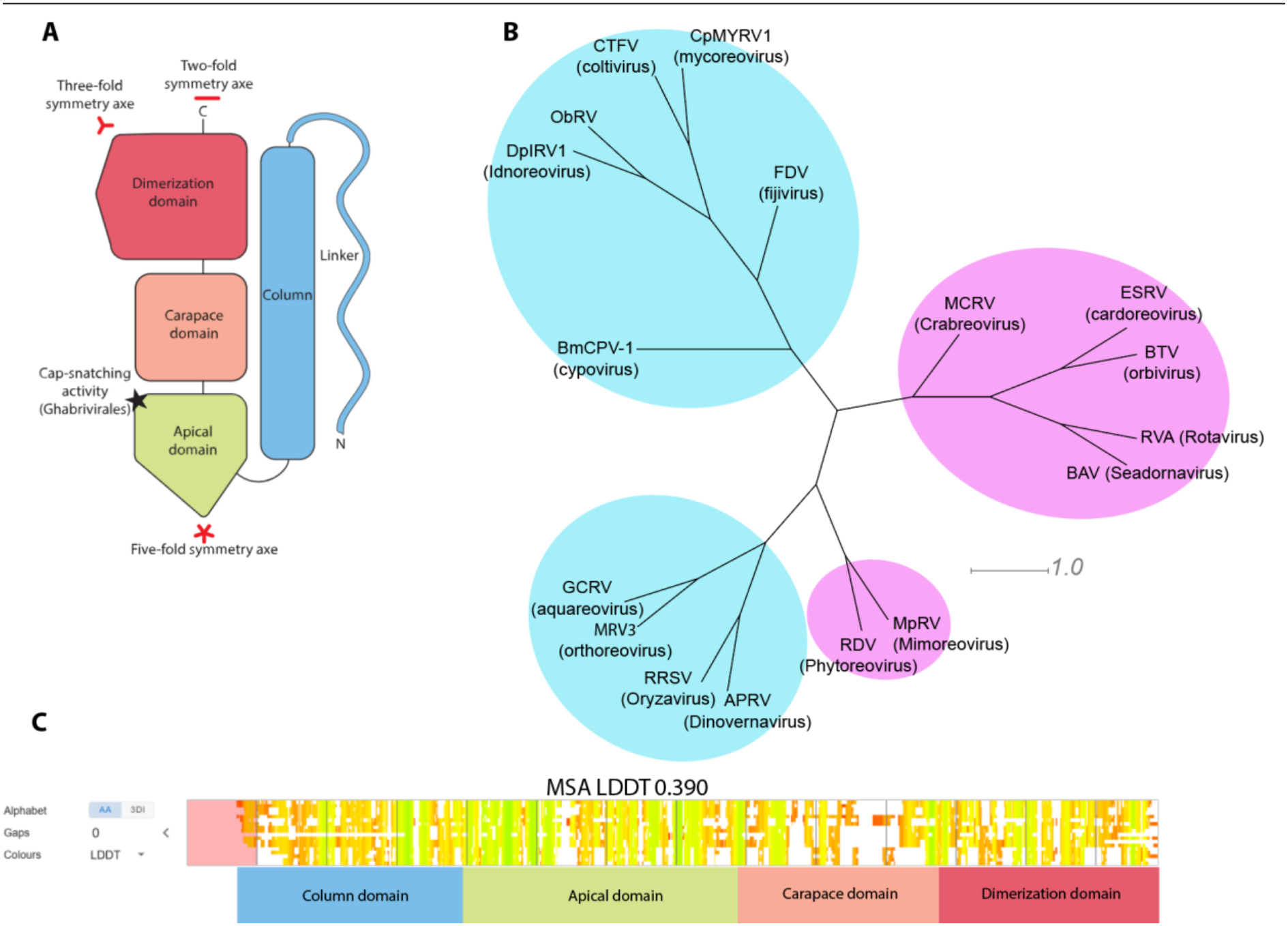
Structural phylogenetic analysis of capsid proteins. A: Common topology of T=2 subcore proteins for *Reovirales* viruses. B: Phylogenetic tree of the *Reovirales* order based upon structure of the subcore protein. In blue virus member of *Spinareoviridae*, in magenta viruses member of *Sedoreoviridae*. The “linker” N-terminus disordered region was removed from the structure to produce a consistent tree. C: Foldmason similarity map, showing the structural alignment of sequences heat colored by LDDT score. Indicated below are domains as described in A. (https://search.foldseek.com/result/foldmason/J3p8cYoPN72g3M-Z6zleTbrqxseFkj6BD9FKMw)

To improve alignment quality, the disordered N-terminal linker was removed from each structure up to the first β-strand. The resulting tree (MSA LDDT = 0.39; Figure 7B) is consistent with the phylogeny inferred from RdRp sequence comparison and resolves four major similarity groups, two within each family. *Reovirales* T=2 capsid proteins can be divided into structural domains (Figure 7A; Zhang et al., 2023), which differ in their degree of structural conservation. The carapace domain is the least conserved of these (Figure 7C), and because it contributes a large fraction of the aligned residues, the relative topology of the four groups is sensitive to the inclusion or exclusion of individual structures.. Of note, the T=2 layers from *Spinareoviridae* family are more diversified than those of *Sedoreoviridae*.

#### Structure-based phylogeny of *Reovirales* RdRp

The RdRp is the most conserved protein within the *Riboviria*, and sequence-based MSA of RdRps are widely used to infer viral phylogeny and define taxonomy. To assess whether structural information recapitulates these relationships, we performed a structure-based phylogenetic analysis of RdRp from representative *Reovirales* viruses using the same MSTA approach applied to capsid proteins.

The RdRp of *Reovirales* comprises three major regions: an N-terminal domain, a central polymerase domain, and a C-terminal domain (Figure 8A). The central polymerase domain is the most conserved (figure 8B) and shares structural similarity with RdRps across *Riboviria*, making it the primary determinant of phylogenetic signal. To improve structural alignment quality, heterogeneous regions within the N-terminal domain were removed (approximately 30–120 amino acids per protein) prior to alignment.

**Figure 8:**
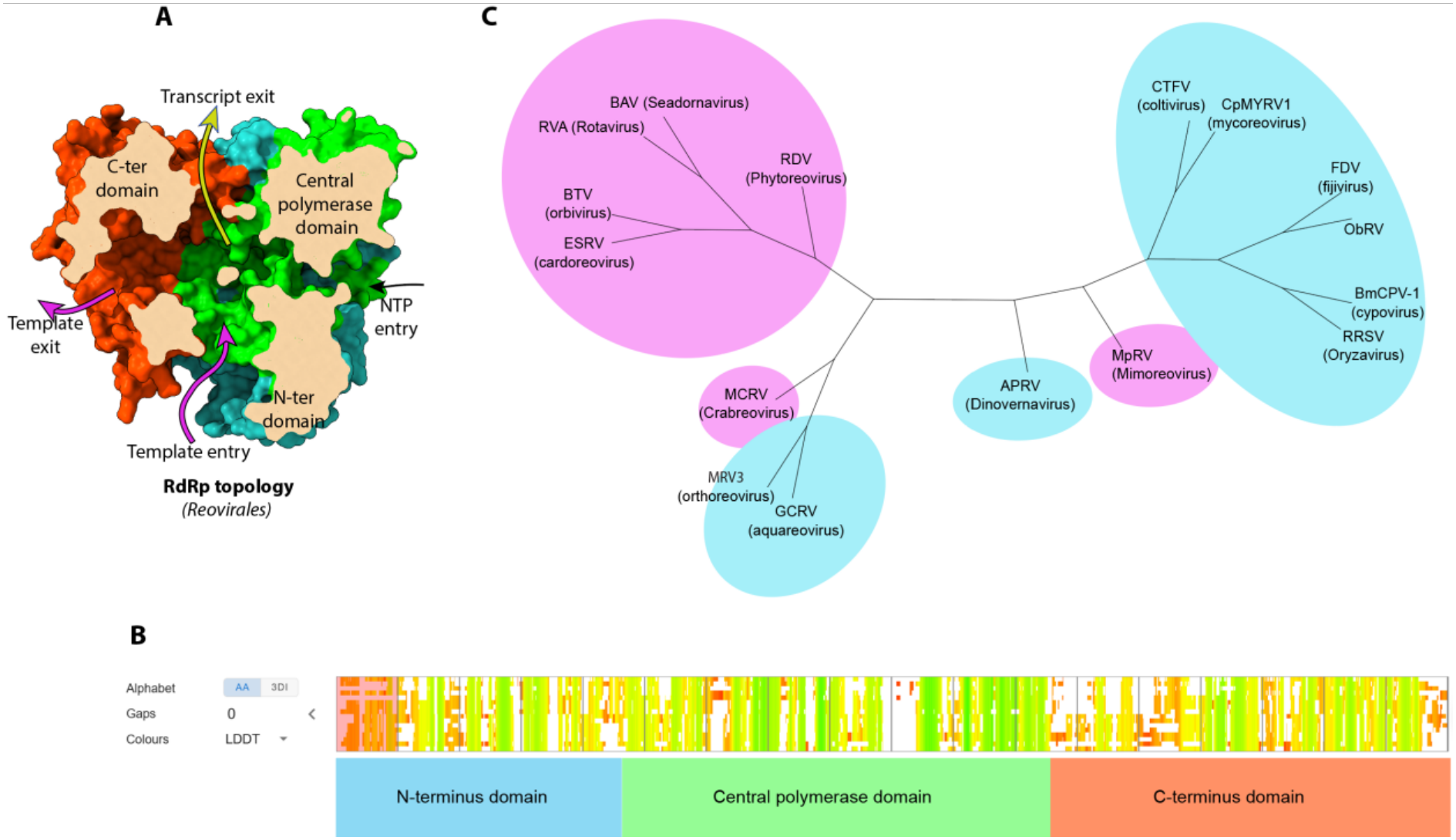
Structural phylogenetic analysis of RdRp. A: Common topology of RdRp proteins for *Reovirales* members. B: The Foldmason similarity map, showing the structural alignment of sequences heat colored by LDDT score. Indicated below are domains as described in A. (https://search.foldseek.com/result/foldmason/9DqbBNsm9DJg-r9MNnQgDNkdGVaW97lmgF-M6w). C: Phylogenetic tree of the *Reovirales* order based upon structure of the RdRp. The blue bubbles depict members of the *Spinareoviridae*, while the magenta bubbles depict members of the *Sedoreoviridae*.

The resulting structure-based tree (MSA LDDT = 0.465) is globally consistent with sequence-based phylogenies (Figure 8C), although some topological differences were observed. Six stable similarity groups were recovered, while deeper branching relationships varied depending on dataset composition. The two major groups corresponding to most *Spinareoviridae* and *Sedoreoviridae* members were clearly separated. However, the Mammalian orthoreovirus 3 (MRV3) and Grass carp reovirus (GCRV) clade did not cluster within the main spinareovirus group, potentially reflecting structural features in the C-terminal domain that more closely resemble those of sedoreoviruses. aquareoviruses and orthoreoviruses are among the closest evolutionary relatives and share a direct evolutionary origin (Attoui et al., 2002a). The acquisition of the sigma-1 fiber is believed to have provided the aquatic ancestor with an advantage of infecting mammalian cells. The close clustering of MRV and GCRV with the crabreoviruses (aquatic viruses), again suggests that sometime along the evolutionary history there has been fluidity of movement of T=2 proteins between ancestral intermediates of what now are known as spinareoviruses and sedoreoviruses. Finally, Aedes pseudoscutellaris reovirus (APRV) and MpRV appeared as outliers, but their positions were unstable upon inclusion or removal of sequences, preventing definitive conclusions (data not shown).

More detailed analysis of the MSA LDDT similarity map of polymerases reveals differences between sedoreovirid and spinoreovirid polymerases (Figure 9). As expected, the central polymerase domain is the most conserved, with a major difference of two beta strands loops insertions present in all spinareovirids (Figure 10) that map to the NTPase-binding interface, a feature characteristic of this family. These structural elements were absent from sedoreoviruses and other reoviruses analyzed. The presence of these two loops therefore represents a structural signature of turreted reoviruses and may provide an additional criterion for family-level assignment. Notably, orbiviruses also carry a unique insertion in this region. The greatest structural divergence lies in the C-terminal domain of the RdRp, which governs transcript and template exit, and is particularly pronounced between sedoreovirids and spinareovirids. This likely reflects the different topologies of their capping systems, which may impose distinct constraints on RdRp architecture in the two families.

**Figure 9:**
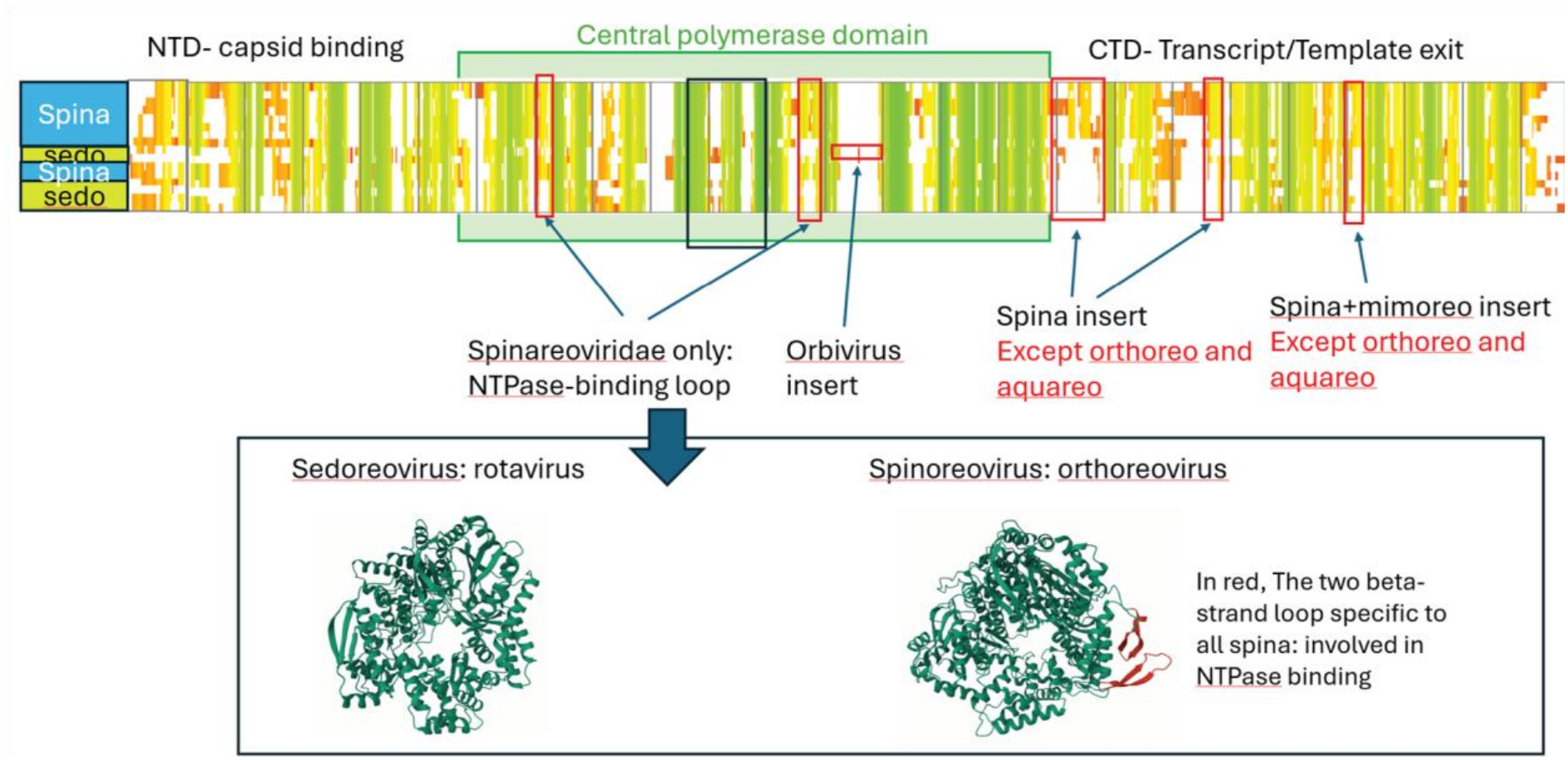
Identification of regions of interest in the FoldMason similarity map, showing the structural alignment of sequences heat-colored by LDDT score. Two β-strand loops at the surface of the spinareovirus RdRp correspond to the binding interface with the NTPase, a spinareovirus-specific enzyme.

## Discussion

The present study illustrates how recent advances in AI-based protein structure prediction can overcome one of the longstanding limitations of viral genomics: the functional annotation of highly divergent proteins. Many viral proteins, particularly those encoded by RNA viruses, show little or no detectable sequence similarity to previously characterized proteins. As a result, a large fraction of viral proteomes remains functionally unannotated when analyzed solely through sequence-based approaches.

By combining AF3 structural modeling with structure similarity searches using Foldseek, we were able to assign functions to several previously uncharacterized proteins across diverse members of the orders *Reovirales* and *Ghabrivirales*. In the case of Colorado tick fever virus, this approach enabled the identification of multiple virion components—including the subcore capsid, core outer layer capsid, and capping turret proteins—despite the absence of detectable sequence similarity. These findings demonstrate that structure-based annotation can substantially extend the functional interpretation of viral genomes and may become a central component of viral genome analysis in the coming years.

Our comparison between AF3 and AF2 indicates that the newer model provides a modest but consistent improvement in structural prediction for divergent viral proteins. Although the overall increase in model confidence was relatively small, the resulting structures frequently produced more significant Foldseek matches, improving the sensitivity of structure-based homology detection and functional annotation. Nevertheless, a small subset of proteins remained difficult to model, including the core proteins of Diadromus pulchellus idnoreovirus (DpIRV1) and Micromonas pusilla reovirus (MpRV). In these cases, models retrieved from existing databases, generated with AF2-based pipelines, yielded substantially higher-confidence predictions.

This discrepancy most likely reflects differences in multiple sequence alignment (MSA) depth rather than in the models themselves. Because both AF3 and AF2 derive structural information primarily from the coevolutionary signal contained in the input MSA, prediction confidence is critically dependent on alignment depth and diversity. For the proteins that failed, the AF3 web server assembled only shallow, gap-rich alignments (for example, fewer than ten sequences for the MpRV core protein), leaving the network with insufficient coevolutionary information to converge on a confident fold. The corresponding database models in BFVD were generated with a ColabFold-based pipeline whose MMseqs2 searches are augmented with large-scale metagenomic and raw sequencing read assemblies (Logan) (Chikhi et al., 2025). For deeply divergent viral proteins, which are typically underrepresented in standard reference databases, these unannotated viral sequences can add the diversity needed to recover a reliable prediction, accounting for the higher confidence obtained despite the use of an older model.

These observations suggest that the limiting factor in structural annotation of divergent viral proteins is often the MSA rather than the prediction model, and that optimal annotation may benefit from integrating predictions across multiple modeling approaches and alignment strategies.

One of the most striking observations emerging from this study is the identification of capsid proteins for Micromonas pusilla reovirus. Previous analysis suggested that the subcore T=2 protein of MpRV is the VP3 (Attoui et al., 2006), and this is now confirmed by structural modelling. Hydrophobicity profile analyses suggest that the T=13 protein that forms the outer layer of the core is likely the VP8 of MpRV. Hence, the core of MpRV is therefore likely composed of VP3 and VP8. Surprisingly, structural modeling revealed that the MpRV VP5 protein adopts a fold closely related to the birnavirus capsid protein VP2. This architecture differs substantially from the core outer layer T=13 proteins typically found in sedoreoviruses, suggesting that the T=13 capsid-like protein of MpRV has a distinct evolutionary origin. The presence of a birnavirus-like capsid architecture within a member of the order *Reovirales* is particularly unexpected, as these virus groups are generally considered to possess distinct virion assembly pathways and capsid organizations. Birnaviruses occupy an unusual position among double-stranded RNA viruses and are not currently assigned to a phylum within the *Riboviria*, partly because they encode a permuted RdRp (Pan et al., 2007). The structural similarity observed here therefore suggests that capsid proteins may have been exchanged between deeply divergent viral lineages, potentially through ancient horizontal gene transfer events.

Horizontal gene transfer between viruses has been increasingly recognized as an important mechanism shaping viral evolution, particularly for structural genes involved in virion assembly. The birnavirus-like capsid identified in MpRV suggests that capsid modules may occasionally be replaced during viral evolution, leading to mosaic virion architectures. In this context, Coulibaly and colleagues previously proposed that reovirus capsids may have evolved from a T=2* subcore capsid similar to those found in members of *Ghabrivirales*, with the T=13 intermediate capsid acquired through horizontal gene transfer from a birnavirus-like ancestor (Coulibaly et al., 2005). Initial thoughts suggested that the MpRV capsid may represent a lineage that has retained this ancestral hybrid architecture, whereas the intermediate capsid proteins of other *Reovirales* members may have diverged toward the rotavirus VP6-like structure under subsequent evolutionary pressures. However, electron microscopy analyses indicated that the size of the full MpRV particle purified using a colloidal silica gradient is ∼97 nm. This is by far much larger than the full-size particle of any other member that belongs to family *Sedoreoviridae*. The VP1 of MpRV has been predicted as one of the outer capsid proteins. Except for cypoviruses and dinovernaviruses, all members of order *Reovirales* have an outer capsid/shell which is made of two different proteins. Our previous sequence analyses detected limited similarities between VP5 of MpRV and the rotavirus VP4 (Attoui et al., 2006). Purifying MpRV particles on caesium chloride continuous gradient partially removed outer components, producing particles that are ∼75nm in diameter (equivalent to a full-size particle of a reovirus). Alongside particles, the grids showed a layer of detached proteins that forms capsomeric structures reminiscent of birnavirus T=13 capsomeres. Birnavirus VP2 is involved in cell attachment (Coulibaly et al., 2010), hence the VP5 which forms a second T=13 layer is located in the outer-capsid/shell alongside VP1 is logical and reflects previously proposed structural organisation. This outer T=13 layer may contribute to cell attachment and/or stabilise the virus structure in the aquatic environment.

Structure-based phylogenetic analysis represents a promising complementary approach to traditional sequence-based methods in virology. In this study, phylogenies inferred from structural alignments of both capsid proteins and RdRp were broadly consistent with relationships previously established using sequence comparisons. At the same time, structural alignments enabled the comparison of proteins whose amino acid sequences are too divergent to be reliably aligned using conventional methods. Because protein folds are generally more conserved than primary sequence, structure-based analyses can retain detectable evolutionary signals even after sequence similarity has been largely erased. As structural models become increasingly available for viral proteomes, structure-guided phylogenetic analyses may therefore provide a powerful framework for exploring deep evolutionary relationships among viral proteins that remain inaccessible to sequence-based analyses alone.

Our results highlight the potential of structure-guided analyses to uncover hidden functional and evolutionary connections within the virosphere and suggest that AI-based structural modeling may increasingly enable the functional and evolutionary interpretation of viral genomes even when sequence similarity has been entirely lost.

## Acknowledgement

The authors would like to thank Prof. Corina Brussaard for providing the MpRV-infected Micromonas pusilla lysates that have been used for electron microscopy.

## Data availability

The AlphaFold3 structural models generated in this study, covering the complete proteomes of representative virus species from each genus of the orders *Reovirales* and *Ghabrivirales*, are available in Zenodo under DOI 10.5281/zenodo.25092215. Protein sequences were retrieved from UniProt and experimental structures from the Protein Data Bank under the accession codes listed in Tables 1–3

**Table 2.** Structural coverage of Sedoreoviridae core and capsid proteins. Each cell lists the protein assigned to a structural module and its supporting evidence — an experimentally determined structure (PDB accession, in bold) or an AlphaFold model with its pTM confidence score. Cell colour encodes the annotation status (see legend); amber marks functions newly identified through structural modelling in this study. Question marks denote uncertain assignments; “no” indicates the module is absent in that virus.

| **Genus** | **Virus (abbrev.)** | **Subcore**<br>*T=2* | **Capping enzyme** | **RdRp** | **Core outer layer**<br>*T=13* | **Outer capsid 1** | **Outer capsid 2** | **Seg.** | **Assembly** |
|---|---|---|---|---|---|---|---|---|---|
| ***Cardoreovirus*** | Eriocheir sinensis reovirus 1 (ESRV) | **VP2**<br>pTM = 0.64 | **VP3**<br>pTM = 0.87 | **VP1**<br>pTM = 0.92 | **?**<br>— | **?**<br>— | **?**<br>— | 12 | OP019112 (+12) |
| ***Crabreovirus*** | Mud crab reovirus (MCRV) | **VP3**<br>**7XR3** | **VP2**<br>pTM = 0.32 | **VP1**<br>**7XR3** | **VP12**<br>**7XR2** | **VP11**<br>**7XR2** | **?**<br>— | 12 | GCA_031538095 |
| ***Mimoreovirus*** | Micromonas pusilla reovirus (MpRV) | **VP3**<br>pTM = 0.2<br>*BFVD 79* | **?**<br>— | **VP2**<br>pTM = 0.94 | **VP8?**<br>pTM = 0.16 | **VP1?**<br>pTM = 0.32 | **VP5\***<br>pTM = 0.81 | 11 | GCF_000869105 |
| ***Orbivirus*** | Bluetongue virus (BTV) | **VP3**<br>**2BTV** | **VP4**<br>**2JHC** | **VP1**<br>**6PNS** | **VP7**<br>**2BTV** | **VP2**<br>**3J9D** | **VP5**<br>**3J9E** | 10 | GCF_000854445 |
| ***Phytoreovirus*** | Rice dwarf virus (RDV) | **P3**<br>**1UF2** | **P5**<br>**5X71** | **P1**<br>pTM = 0.91 | **P8**<br>**1UF2** | **P2**<br>pTM = 0.37 | **?**<br>— | 12 | GCF_000850725 |
| ***Rotavirus*** | Rotavirus A (RVA) | **VP2**<br>**4V7Q** | **VP3**<br>**5AF2** | **VP1**<br>**2R7O** | **VP6**<br>**4V7Q** | **VP4**<br>**4V7Q** | **VP7**<br>**4V7Q** | 11 | GCF_000880735 |
| ***Seadornavirus*** | Banna virus (BAV) | **VP2**<br>pTM = 0.64 | **VP3**<br>pTM = 0.92 | **VP1**<br>pTM = 0.92 | **VP8**<br>pTM = 0.84 | **VP4**<br>pTM = 0.83 | **VP9**<br>pTM = 0.64 | 12 | GCF_000858185 |

**Legend**
Experimental structure (PDB)
Confirmed by structural modelling
Newly identified by structural modelling
Not applicable / absent
Seg. = number of genomic segments. Assembly = NCBI RefSeq/GenBank assembly accession; for viruses without an assembly, the first GenBank segment accession is given with the number of additional segments in parentheses. PDB codes are shown in bold monospace; pTM = predicted TM-score from AlphaFold modelling; BFVD = Big Fantastic Virus Database model.

**Table 3.** Structural coverage of Ghabrivirales capsid and RdRp proteins. Each cell lists the protein assigned to a structural module and its supporting evidence — an experimentally determined structure (PDB accession, in bold) or an AlphaFold model with its pTM confidence score. Cell colour encodes the annotation status (see legend); amber marks functions newly identified through structural modelling in this study. Rows are grouped by suborder. Question marks denote uncertain assignments.

| **Family** | **Genus** | **Virus (abbrev.)** | **Capsid**<br>*T=2* | **RdRp** | **Seg.** | **Assembly** |
|---|---|---|---|---|---|---|
| *Suborder* ***Alphatotivirineae*** |  |  |  |  |  |  |
| *Botybirnaviridae* | ***Botybirnavirus*** | Botrytis porri botybirnavirus 1 ( BPBBV1) | **ORF2 (218-825)**<br>pTM = 0.88 | **RdRp**<br>pTM = 0.88 | 2 | GCF_000899715 |
| *Botybirnaviridae* | ***Alphachrysovirus*** | Penicillium chrysogenum virus (PcV) | **double Capsid**<br>**3J3I** | **RdRp**<br>pTM = 0.9 | 4 | GCF_000865945 |
| *Botybirnaviridae* | ***Betachrysovirus*** | Botryosphaeria dothidea chrysovirus 1 (BdCV1) | **ORF2**<br>pTM = 0.66 | **RdRp**<br>pTM = 0.93 | 4 | GCF_004790455 |
| *Megabirnaviridae* | ***Megabirnavirus*** | Rosellinia necatrix megabirnavirus 1 (RnMBV1) | **Capsid**<br>**8B4Z** | **RdRp**<br>pTM = 0.88 | 2 | GCF_000885395 |
| *Monocitiviridae* | ***Monocitivirus*** | Ustilago maydis virus H1 (UmVH1) | **ORF1 (96-687)**<br>pTM = 0.56 | **RdRp (988-1820)**<br>pTM = 0.85 | 1 | GCF_000851465 |
| *Orthototiviridae* | ***Totivirus*** | Saccharomyces cerevisiae virus L-A (ScVLA) | **GAG**<br>**1M1C** | **RdRp (666-1505)**<br>pTM = 0.91 | 1 | GCF_000852145 |
| *Phlegiviridae* | ***Phlegivirus*** | Phlebiopsis gigantea mycovirus (PgLV1) | **ORF1 (826-1900)**<br>pTM = 0.75 | **RdRp**<br>pTM = 0.85 | 1 | GCF_000888155 |
| *Pseudototiviridae* | ***Eimeriavirus*** | Eimeria tenella RNA virus 1 (EtRV1) | **Capsid**<br>pTM = 0.92 | **RdRp**<br>pTM = 0.86 | 1 | GCF_000929115 |
| *Pseudototiviridae* | ***Leishmaniavirus*** | Leishmania RNA virus 1 (LRV1) | **Capsid**<br>**6Y83** | **RdRp**<br>pTM = 0.93 | 1 | GCF_000848325 |
| *Pseudototiviridae* | ***Trichomonasvirus*** | Trichomonas vaginalis virus 2 (TVV2) | **Capsid**<br>**7M12** | **RdRp**<br>pTM = 0.71 | 1 | GCF_000852245 |
| *Pseudototiviridae* | ***Victorivirus*** | Helminthosporium victoriae virus 190S (HvV190S) | **Capsid**<br>pTM = 0.96 | **RdRp**<br>pTM = 0.94 | 1 | GCF_000852005 |
| *Quadriviridae* | ***Quadrivirus*** | Rosellinia necatrix quadrivirus 1 (RnQV1) | **Double capsid**<br>**5ND1** | **RdRp**<br>pTM = 0.76 | 4 | GCA_003971625 |
| *Spiciviridae* | ***Spicivirus*** | Spissistilus festinus virus 1 (SpFV1) | **ORF1 (344-1045)**<br>pTM = 0.93 | **RdRp (114-1338)**<br>pTM = 0.90 | 1 | GCF_000888455 |
| *Suborder* ***Betatotivirineae*** |  |  |  |  |  |  |
| *Artiviridae* | ***Artivirus*** | Omono River virus (OMRV) | **Capsid**<br>**7D0K** | **RdRp**<br>pTM = 0.95 | 1 | GCF_001926655 |
| *Giardiaviridae* | ***Giardiavirus*** | Giardia lamblia virus (GLV) | **GAG?**<br>pTM = 0.16 | **RdRp (850-1907)**<br>pTM = 0.51 | 1 | GCF_000854825 |
| *Inseviridae* | ***Insevirus*** | Hubei toti-like virus 12 (HTLV12) | **ORF1**<br>pTM = 0.84 | **RdRp**<br>pTM = 0.91 | 1 | GCF_001967115 |
| *Lebotiviridae* | ***Lebotivirus*** | Leptopilina boulardi Toti-like virus (LbTLV) | **ORF1 (864-1550)**<br>pTM = 0.91 | **RdRp**<br>pTM = 0.95 | 1 | GCF_000926255 |
| *Megatotiviridae* | ***Megatotivirus*** | Picoa juniperi megatotivirus 1 (PjMTV1) | **ORF1**<br>pTM = 0.24 | **RdRp (324-1708)**<br>pTM = 0.93 | 1 | GCA_031235755 |
| *Ootiviridae* | ***Ootivirus*** | Pythium polare RNA virus 1 (PpRV1) | **Capsid**<br>pTM = 0.23<br>*BFVD 80.20* | **RdRp**<br>pTM = 0.93 | 1 | GCF_004130755 |
| *Pistolviridae* | ***Pistolvirus*** | Piscine myocarditis virus AL V-708 (PMCV) | **Capsid?**<br>pTM = 0.38 | **RdRp**<br>pTM = 0.91 | 1 | GCF_000892155 |
| *Yadonushiviridae* | ***Yadonushivirus*** | Yado-nushi virus 1 (YnV1) | **ORF1?**<br>pTM = 0.18 | **RdRp**<br>pTM = 0.70 | 1 | GCF_003956545 |
| *Suborder* ***Gammatotivirineae*** |  |  |  |  |  |  |
| *Alternaviridae* | ***Alternavirus*** | Fusarium oxysporum alternavirus 1 (FoAV1) | **M2**<br>pTM = 0.62 | **RdRp**<br>pTM = 0.84 | 4 | GCA_000874585 |

**Legend**
Experimental structure (PDB)
Confirmed by structural modelling
Newly identified by structural modelling
Uncertain / not applicable
Seg. = number of genomic segments. Assembly = NCBI RefSeq/GenBank assembly accession. Residue ranges in parentheses indicate the modelled region of a polyprotein. PDB codes are shown in bold monospace; pTM = predicted TM-score from AlphaFold modelling; BFVD = Big Fantastic Virus Database model.

## Author contributions

H.A. and P.L.M. designed the study. F.M.J. performed the experimental work and electron microscopy and contributed to writing the manuscript. D.M. and G.T. contributed to the structural modeling and structure-based phylogenetic analyses. P.L.M. carried out the structural modeling and phylogenetic analyses and wrote the manuscript. H.A. carried out the experimental work and wrote the manuscript. E.d.C., P.D.T. and J.M. contributed to writing the manuscript. All authors read and approved the final manuscript.

## Material and methods

### Terminology note

The layers of *Reovirales* virions are named inconsistently across the literature. We use terms grounded in the biochemical stability and independent purifiability of each layer: *subcore* for the innermost T=2 shell, *core* for the structure formed by the two inner layers, and *outer capsid* for the outermost layer.

### Structural modeling

Representative sequences were selected for each *Reovirales* and *Ghabrivirales* genus, using reference sequences that are in common with ViralZone (De Castro et al., 2024), ICTV Virus Metadata Resource spreadsheet <u>VMR_MSL40.v1</u> (https://ictv.global/vmr) and UniProt reference proteomes (UniProt Consortium, 2025) (see Table S1). The sequences were extracted from UniProt entries and structure was predicted using Alphafold v.3.0.1 (AF3) (Abramson et al., 2024) in the Google DeepMind web user interface (www.alphafoldserver.com). All settings were set to default. AF3 output proposes five models, we used the top ranked.

Model quality was assessed using two confidence metrics. The first is the predicted Local Distance Difference Test (pLDDT) (Guo et al., 2022; Mariani et al., 2013), a per-atom confidence estimate on a 0–100 scale, with higher values indicating greater confidence. Models are colored by pLDDT: dark blue, very high confidence (>90); light blue, confident (70–90); yellow, low confidence (50–70); and orange, very low confidence (<50). The second is the predicted template modeling (pTM) score, derived from the template modeling (TM) score, which reflects the accuracy of the overall structure (Xu and Zhang, 2010; Zhang and Skolnick, 2004). A pTM score above 0.5 indicates that the predicted fold is likely to resemble the true structure.

AF3 models were compared with structures from the Viro3D, BFVD and SWISS-MODEL databases (Bienert et al., 2017). These structures were predicted mostly with AlphaFold2 (AF2) using protein-specific multiple sequence alignments (MSAs). BFVD reports a ColabFold whole-protein pLDDT score, which is not directly comparable to pTM.

### Structural similarity search

Models produced by AF3 were submitted to a Foldseek search (van Kempen et al., 2024) in 3Di mode against the PDB100 database. Foldseek discretizes each protein structure into a sequence over a 20-state structural alphabet, the 3Di alphabet, in which each residue is encoded not by its amino acid identity but by the geometric conformation of its tertiary interaction with its spatially nearest residue. This reduces structural comparison to a fast sequence-alignment problem while retaining sensitivity to three-dimensional fold, allowing homologs to be detected even where sequence similarity has diverged beyond the reach of conventional sequence-based searches. This structure-based approach is particularly valuable for viral proteins, whose sequences often diverge to the point where little or no detectable similarity remains, even though their folds are conserved. All hits were manually analysed to establish relevant functional homologies.

### Structure-based phylogeny

We applied FoldMason (Gilchrist et al., 2026), a progressive multiple structure alignment (MSTA) method that combines the pairwise structural aligners Foldseek and TM-align to generate multiple structural alignments. FoldMason builds the alignment progressively along a guide tree, and the resulting structure-based groupings can be exported in Newick format and interpreted as classical phylogenetic trees, where branching topology reflects structural (and, by inference, evolutionary) relatedness rather than sequence divergence. Newick files were viewed in Dendroscope to produce the final trees.

FoldMason additionally reports a per-column and per-residue LDDT (Local Distance Difference Test) score for the resulting MSA, which provides a quantitative, superposition-free estimate of local structural agreement across all aligned structures at each position. Because well-conserved structural elements yield high LDDT values while variable or poorly aligned regions score low, the per-residue LDDT profile highlights which portions of the alignment are structurally consistent across the protein set. This allows conserved structural domains to be identified directly from the alignment and distinguished from flexible or divergent regions, offering an additional layer of information about domain architecture and its conservation across the compared proteins.

### Electron microscopy analysis of MpRV particles

MpRV growth in the algal host *Micromonas pusilla* (strain LAC38) was previously reported (Attoui et al., 2006). MpRV particles were purified by centrifugation through preformed linear Percoll gradients prepared in a buffer containing 150 mM NaCl, 250 mM sucrose, 1 mM MgCl₂, 4 mM CaCl₂ and 10 mM Tris-HCl (pH 8.0). Gradients were centrifuged at 110,000 × g for 45 min at 10°C and virus-containing bands were recovered.

To investigate the organization of the virion layers, Percoll-purified particles were further subjected to discontinuous CsCl gradient centrifugation as previously described for other sedoreoviruses. In parallel, purified virions were treated with CaCl₂ to a final concentration of 1.5 M and incubated at 37°C for up to 30 min.

Virus preparations were adsorbed onto formvar-coated carbon grids, stained with 2% potassium phosphotungstate and examined using a Philips Morgagni 268 transmission electron microscope.

## References

Abramson, J., Adler, J., Dunger, J., Evans, R., Green, T., Pritzel, A., Ronneberger, O., Willmore, L., Ballard, A.J., Bambrick, J., Bodenstein, S.W., Evans, D.A., Hung, C.-C., O’Neill, M., Reiman, D., Tunyasuvunakool, K., Wu, Z., Žemgulytė, A., Arvaniti, E., Beattie, C., Bertolli, O., Bridgland, A., Cherepanov, A., Congreve, M., Cowen-Rivers, A.I., Cowie, A., Figurnov, M., Fuchs, F.B., Gladman, H., Jain, R., Khan, Y.A., Low, C.M.R., Perlin, K., Potapenko, A., Savy, P., Singh, S., Stecula, A., Thillaisundaram, A., Tong, C., Yakneen, S., Zhong, E.D., Zielinski, M., Žídek, A., Bapst, V., Kohli, P., Jaderberg, M., Hassabis, D., Jumper, J.M., 2024. Accurate structure prediction of biomolecular interactions with AlphaFold 3. Nature 630, 493–500. 10.1038/s41586-024-07487-w

Abrescia, N.G.A., Bamford, D.H., Grimes, J.M., Stuart, D.I., 2012. Structure unifies the viral universe. Annu. Rev. Biochem. 81, 795–822. 10.1146/annurev-biochem-060910-095130

Attoui, H., Fang, Q., Jaafar, F.M., Cantaloube, J.-F., Biagini, P., de Micco, P., de Lamballerie, X., 2002a. Common evolutionary origin of aquareoviruses and orthoreoviruses revealed by genome characterization of Golden shiner reovirus, Grass carp reovirus, Striped bass reovirus and golden ide reovirus (genus Aquareovirus, family Reoviridae). J. Gen. Virol. 83, 1941–1951. 10.1099/0022-1317-83-8-1941

Attoui, H., Jaafar, F.M., Belhouchet, M., de Micco, P., de Lamballerie, X., Brussaard, C.P.D., 2006. Micromonas pusilla reovirus: a new member of the family Reoviridae assigned to a novel proposed genus (Mimoreovirus). J. Gen. Virol. 87, 1375–1383. 10.1099/vir.0.81584-0

Attoui, H., Mohd Jaafar, F., Biagini, P., Cantaloube, J.F., de Micco, P., Murphy, F.A., de Lamballerie, X., 2002b. Genus Coltivirus (family Reoviridae): genomic and morphologic characterization of Old World and New World viruses. Arch. Virol. 147, 533–561. 10.1007/s007050200005

Attoui, H., Mohd Jaafar, F., de Micco, P., de Lamballerie, X., 2005. Coltiviruses and seadornaviruses in North America, Europe, and Asia. Emerg. Infect. Dis. 11, 1673–1679. 10.3201/eid1111.050868

Bienert, S., Waterhouse, A., de Beer, T.A.P., Tauriello, G., Studer, G., Bordoli, L., Schwede, T., 2017. The SWISS-MODEL Repository—new features and functionality. Nucleic Acids Res. 45, D313–D319. 10.1093/nar/gkw1132

Bigot, Y., Drezen, J.M., Sizaret, P.Y., Rabouille, A., Hamelin, M.H., Periquet, G., 1995. The genome segments of DpRV, a commensal reovirus of the wasp Diadromus pulchellus (Hymenoptera). Virology 210, 109–119. 10.1006/viro.1995.1322

Chappell, J.D., Prota, A.E., Dermody, T.S., Stehle, T., 2002. Crystal structure of reovirus attachment protein sigma1 reveals evolutionary relationship to adenovirus fiber. EMBO J. 21, 1–11. 10.1093/emboj/21.1.1

Cheng, S., Brooks, C.L., 2013. Viral capsid proteins are segregated in structural fold space. PLoS Comput. Biol. 9, e1002905. 10.1371/journal.pcbi.1002905

Chikhi, R., Lemane, T., Loll-Krippleber, R., Montoliu-Nerin, M., Raffestin, B., Camargo, A.P., Miller, C.J., Fiamenghi, M.B., Agustinho, D.P., Majidian, S., Autric, G., Hugues, M., Lee, J., Faure, R., Curry, K.D., Sousa, J.A.M. de, Rocha, E.P.C., Koslicki, D., Medvedev, P., Gupta, P., Shen, J., Morales-Tapia, A., Sihuta, K., Roy, P.J., Brown, G.W., Edgar, R.C., Korobeynikov, A., Steinegger, M., Lareau, C.A., Peterlongo, P., Babaian, A., 2025. Logan: Planetary-Scale Genome Assembly Surveys Life’s Diversity. 10.1101/2024.07.30.605881

Coulibaly, F., Chevalier, C., Delmas, B., Rey, F.A., 2010. Crystal structure of an Aquabirnavirus particle: insights into antigenic diversity and virulence determinism. J. Virol. 84, 1792–1799. 10.1128/JVI.01536-09

Coulibaly, F., Chevalier, C., Gutsche, I., Pous, J., Navaza, J., Bressanelli, S., Delmas, B., Rey, F.A., 2005. The birnavirus crystal structure reveals structural relationships among icosahedral viruses. Cell 120, 761–772. 10.1016/j.cell.2005.01.009

De Castro, E., Hulo, C., Masson, P., Auchincloss, A., Bridge, A., Le Mercier, P., 2024. ViralZone 2024 provides higher-resolution images and advanced virus-specific resources. Nucleic Acids Res. 52, D817–D821. 10.1093/nar/gkad946

de la Higuera, I., Kasun, G.W., Torrance, E.L., Pratt, A.A., Maluenda, A., Colombet, J., Bisseux, M., Ravet, V., Dayaram, A., Stainton, D., Kraberger, S., Zawar-Reza, P., Goldstien, S., Briskie, J.V., White, R., Taylor, H., Gomez, C., Ainley, D.G., Harding, J.S., Fontenele, R.S., Schreck, J., Ribeiro, S.G., Oswald, S.A., Arnold, J.M., Enault, F., Varsani, A., Stedman, K.M., 2020. Unveiling Crucivirus Diversity by Mining Metagenomic Data. mBio 11, e01410–20. 10.1128/mBio.01410-20

Duncan, R., Nagy, E., Krell, P.J., Dobos, P., 1987. Synthesis of the infectious pancreatic necrosis virus polyprotein, detection of a virus-encoded protease, and fine structure mapping of genome segment A coding regions. J. Virol. 61, 3655–3664. 10.1128/JVI.61.12.3655-3664.1987

Gilchrist, C.L.M., Mirdita, M., Steinegger, M., 2026. Multiple protein structure alignment at scale with FoldMason. Science 391, 485–488. 10.1126/science.ads6733

Graham, R.I., Rao, S., Sait, S.M., Attoui, H., Mertens, P.P.C., Hails, R.S., Possee, R.D., 2008. Sequence analysis of a reovirus isolated from the winter moth Operophtera brumata (Lepidoptera: Geometridae) and its parasitoid wasp Phobocampe tempestiva (Hymenoptera: Ichneumonidae). Virus Res. 135, 42–47. 10.1016/j.virusres.2008.02.005

Guo, H.-B., Perminov, A., Bekele, S., Kedziora, G., Farajollahi, S., Varaljay, V., Hinkle, K., Molinero, V., Meister, K., Hung, C., Dennis, P., Kelley-Loughnane, N., Berry, R., 2022. AlphaFold2 models indicate that protein sequence determines both structure and dynamics. Sci. Rep. 12, 10696. 10.1038/s41598-022-14382-9

Illergård, K., Ardell, D.H., Elofsson, A., 2009. Structure is three to ten times more conserved than sequence--a study of structural response in protein cores. Proteins 77, 499–508. 10.1002/prot.22458

Jumper, J., Evans, R., Pritzel, A., Green, T., Figurnov, M., Ronneberger, O., Tunyasuvunakool, K., Bates, R., Žídek, A., Potapenko, A., Bridgland, A., Meyer, C., Kohl, S.A.A., Ballard, A.J., Cowie, A., Romera-Paredes, B., Nikolov, S., Jain, R., Adler, J., Back, T., Petersen, S., Reiman, D., Clancy, E., Zielinski, M., Steinegger, M., Pacholska, M., Berghammer, T., Bodenstein, S., Silver, D., Vinyals, O., Senior, A.W., Kavukcuoglu, K., Kohli, P., Hassabis, D., 2021. Highly accurate protein structure prediction with AlphaFold. Nature 596, 583–589. 10.1038/s41586-021-03819-2

Kazlauskas, D., Dayaram, A., Kraberger, S., Goldstien, S., Varsani, A., Krupovic, M., 2017. Evolutionary history of ssDNA bacilladnaviruses features horizontal acquisition of the capsid gene from ssRNA nodaviruses. Virology 504, 114–121. 10.1016/j.virol.2017.02.001

Kazlauskas, D., Varsani, A., Koonin, E.V., Krupovic, M., 2019. Multiple origins of prokaryotic and eukaryotic single-stranded DNA viruses from bacterial and archaeal plasmids. Nat. Commun. 10, 3425. 10.1038/s41467-019-11433-0

Kim, R.S., Levy Karin, E., Mirdita, M., Chikhi, R., Steinegger, M., 2025. BFVD-a large repository of predicted viral protein structures. Nucleic Acids Res. 53, D340–D347. 10.1093/nar/gkae1119

Krupovic, M., Bamford, D.H., 2008. Virus evolution: how far does the double beta-barrel viral lineage extend? Nat. Rev. Microbiol. 6, 941–948. 10.1038/nrmicro2033

Krupovic, M., Koonin, E.V., 2015. Polintons: a hotbed of eukaryotic virus, transposon and plasmid evolution. Nat. Rev. Microbiol. 13, 105–115. 10.1038/nrmicro3389

Krupovic, M., Koonin, E.V., 2014. Evolution of eukaryotic single-stranded DNA viruses of the Bidnaviridae family from genes of four other groups of widely different viruses. Sci. Rep. 4, 5347. 10.1038/srep05347

Krupovic, M., Ravantti, J.J., Bamford, D.H., 2009. Geminiviruses: a tale of a plasmid becoming a virus. BMC Evol. Biol. 9, 112. 10.1186/1471-2148-9-112

Kufareva, I., Abagyan, R., 2012. Methods of protein structure comparison. Methods Mol. Biol. 857, 231–257. 10.1007/978-1-61779-588-6_10

Litvin, U., Lytras, S., Jack, A., Robertson, D.L., Hughes, J., Grove, J., 2025. Viro3D: a comprehensive database of virus protein structure predictions. Mol. Syst. Biol. 21, 1599–1617. 10.1038/s44320-025-00147-9

Mariani, V., Biasini, M., Barbato, A., Schwede, T., 2013. lDDT: a local superposition-free score for comparing protein structures and models using distance difference tests. Bioinformatics 29, 2722– 2728. 10.1093/bioinformatics/btt473

Matthijnssens, J., Attoui, H., Bányai, K., Brussaard, C.P.D., Danthi, P., Del Vas, M., Dermody, T.S., Duncan, R., Fāng, Q., Johne, R., Mertens, P.P.C., Mohd Jaafar, F., Patton, J.T., Sasaya, T., Suzuki, N., Wei, T., 2022a. ICTV Virus Taxonomy Profile: Spinareoviridae 2022. J. Gen. Virol. 103, 001781. 10.1099/jgv.0.001781

Matthijnssens, J., Attoui, H., Bányai, K., Brussaard, C.P.D., Danthi, P., Del Vas, M., Dermody, T.S., Duncan, R., Fāng 方勤, Q., Johne, R., Mertens, P.P.C., Mohd Jaafar, F., Patton, J.T., Sasaya 笹谷孝英, T., Suzuki 鈴木信弘, N., Wei 魏太云, T., 2022b. ICTV Virus Taxonomy Profile: Sedoreoviridae 2022. J. Gen. Virol. 103, 001782. 10.1099/jgv.0.001782

McClain, B., Settembre, E., Temple, B.R.S., Bellamy, A.R., Harrison, S.C., 2010. X-ray crystal structure of the rotavirus inner capsid particle at 3.8 A resolution. J. Mol. Biol. 397, 587–599. 10.1016/j.jmb.2010.01.055

Mifsud, J.C.O., Lytras, S., Oliver, M.R., Toon, K., Costa, V.A., Holmes, E.C., Grove, J., 2024. Mapping glycoprotein structure reveals Flaviviridae evolutionary history. Nature 633, 695–703. 10.1038/s41586-024-07899-8

Mirdita, M., Schütze, K., Moriwaki, Y., Heo, L., Ovchinnikov, S., Steinegger, M., 2022. ColabFold: making protein folding accessible to all. Nat. Methods 19, 679–682. 10.1038/s41592-022-01488-1

Mohd Jaafar, F., Belhouchet, M., Belaganahalli, M., Tesh, R.B., Mertens, P.P.C., Attoui, H., 2014. Full-genome characterisation of Orungo, Lebombo and Changuinola viruses provides evidence for co-evolution of orbiviruses with their arthropod vectors. PloS One 9, e86392. 10.1371/journal.pone.0086392

Mohd Jaafar, F., Goodwin, A.E., Belhouchet, M., Merry, G., Fang, Q., Cantaloube, J.-F., Biagini, P., de Micco, P., Mertens, P.P.C., Attoui, H., 2008. Complete characterisation of the American grass carp reovirus genome (genus Aquareovirus: family Reoviridae) reveals an evolutionary link between aquareoviruses and coltiviruses. Virology 373, 310–321. 10.1016/j.virol.2007.12.006

Moi, D., Bernard, C., Steinegger, M., Nevers, Y., Langleib, M., Dessimoz, C., 2025. Structural phylogenetics unravels the evolutionary diversification of communication systems in gram-positive bacteria and their viruses. Nat. Struct. Mol. Biol. 32, 2492–2502. 10.1038/s41594-025-01649-8

Munke, A., Kimura, K., Tomaru, Y., Wang, H., Yoshida, K., Mito, S., Hongo, Y., Okamoto, K., 2022. Primordial Capsid and Spooled ssDNA Genome Structures Unravel Ancestral Events of Eukaryotic Viruses. mBio 13, e0015622. 10.1128/mbio.00156-22

Pan, J., Vakharia, V.N., Tao, Y.J., 2007. The structure of a birnavirus polymerase reveals a distinct active site topology. Proc. Natl. Acad. Sci. U. S. A. 104, 7385–7390. 10.1073/pnas.0611599104

Procházková, M., Füzik, T., Grybchuk, D., Falginella, F.L., Podešvová, L., Yurchenko, V., Vácha, R., Plevka, P., 2021. Capsid Structure of Leishmania RNA Virus 1. J. Virol. 95, e01957–20. 10.1128/JVI.01957-20

Roux, S., Enault, F., Bronner, G., Vaulot, D., Forterre, P., Krupovic, M., 2013. Chimeric viruses blur the borders between the major groups of eukaryotic single-stranded DNA viruses. Nat. Commun. 4, 2700. 10.1038/ncomms3700

Simmonds, P., Butković, A., Grove, J., Mayne, R., Mifsud, J.C.O., Beer, M., Bukh, J., Drexler, J.F., Kapoor, A., Lohmann, V., Smith, D.B., Stapleton, J.T., Vasilakis, N., Kuhn, J.H., 2025. Taxonomic expansion and reorganization of Flaviviridae. Nat. Microbiol. 10, 3026–3037. 10.1038/s41564-025-02134-0

UniProt Consortium, 2025. UniProt: the Universal Protein Knowledgebase in 2025. Nucleic Acids Res. 53, D609–D617. 10.1093/nar/gkae1010

van Kempen, M., Kim, S.S., Tumescheit, C., Mirdita, M., Lee, J., Gilchrist, C.L.M., Söding, J., Steinegger, M., 2024. Fast and accurate protein structure search with Foldseek. Nat. Biotechnol. 42, 243–246. 10.1038/s41587-023-01773-0

Woo, A.C., Gaia, M., Guglielmini, J., Da Cunha, V., Forterre, P., 2021. Phylogeny of the Varidnaviria Morphogenesis Module: Congruence and Incongruence With the Tree of Life and Viral Taxonomy. Front. Microbiol. 12, 704052. 10.3389/fmicb.2021.704052

Xu, J., Zhang, Y., 2010. How significant is a protein structure similarity with TM-score = 0.5? Bioinformatics 26, 889–895. 10.1093/bioinformatics/btq066

Yutin, N., Bäckström, D., Ettema, T.J.G., Krupovic, M., Koonin, E.V., 2018. Vast diversity of prokaryotic virus genomes encoding double jelly-roll major capsid proteins uncovered by genomic and metagenomic sequence analysis. Virol. J. 15, 67. 10.1186/s12985-018-0974-y

Zhang, Q., Gao, Y., Baker, M.L., Liu, S., Jia, X., Xu, H., He, J., Kaelber, J.T., Weng, S., Jiang, W., 2023. The structure of a 12-segmented dsRNA reovirus: New insights into capsid stabilization and organization. PLOS Pathog. 19, e1011341. 10.1371/journal.ppat.1011341

Zhang, Y., Skolnick, J., 2004. Scoring function for automated assessment of protein structure template quality. Proteins 57, 702–710. 10.1002/prot.20264

Zheng, H., Yu, L., Wei, C., Hu, D., Shen, Y., Chen, Z., Li, Y., 2000. Assembly of Double-Shelled, Virus-Like Particles in Transgenic Rice Plants Expressing Two Major Structural Proteins of Rice Dwarf Virus. J. Virol. 74, 9808–9810. 10.1128/jvi.74.20.9808-9810.2000

